# The AUG spanning the 5′ UGGAA repeat boundary drives pentapeptide repeat protein synthesis in SCA31

**DOI:** 10.64898/2026.12.01.770672

**Authors:** Yuki Aoki, Ryota Uozumi, Shoshin Akamine, Shiho Gotoh, Koujin Miura, Miyabi Uozumi, Shizuko Kondo, Tesshin Miyamoto, Hiroshi Shintaku, Yoshitaka Nagai, Kinya Ishikawa, Manabu Ikeda, Kohji Mori

**Affiliations:** Department of Psychiatry, Graduate School of Medicine, The University of Osaka, Suita, Osaka, Japan; Department of Pathology, Institute of SCIENCE TOKYO Hospital, Institute of SCIENCE TOKYO, 1-5-45, Yushima, Bunkyo-Ku, Tokyo, 113-8519, Japan; Department of Neurology and Neurological Science, Graduate School, Institute of SCIENCE TOKYO, 1-5-45, Yushima, Bunkyo-ku, Tokyo, 113-8510, Japan; Department of Neurology, Faculty of Medicine, Kindai University, Sakai, Osaka, Japan; Life Science Research Institute, Kindai University, Sakai, Osaka, Japan; Department of Personalized Genomic Medicine for Health, Graduate School, Institute of SCIENCE TOKYO, 1-5-45, Yushima, Bunkyo-Ku, Tokyo, 113-8519, Japan

**Author notes:** **Corresponding author:** Kohji Mori, M.D., Ph.D. Department of Psychiatry, Graduate School of Medicine, The University of Osaka Yamadaoka 2-2, Suita, Osaka, 565-0871, Japan.

**Keywords:** Spinocerebellar ataxia type 31, hnRNP L, hnRNP K, RNA-binding protein, repeat RNA, translation initiation

## Abstract

Expansion of short DNA repeats can cause neurodegeneration through toxic RNAs and proteins. In spinocerebellar ataxia type 31 (SCA31), bidirectional transcription of a single repeat insertion at the *BEAN1/TK2* locus generates *BEAN1*-direction UGGAA and *TK2*-direction UUCCA repeat RNAs. UGGAA RNA produces a pentapeptide repeat protein (PPR), but how translation initiates remains unclear. We show that efficient PPR production depends on an AUG spanning the 5′ UGGAA repeat boundary, despite multiple internal AUGs. Substitution of this AUG with CCG abolished detectable PPR in cellular and cell-free assays and attenuated cytotoxicity without significantly altering repeat RNA levels. UUCCA repeat expression induced cytotoxicity without detectable repeat-derived proteins. Depletion of the RNA-binding protein hnRNPL increased both repeat RNAs and, in the *BEAN1*-direction model, enhanced PPR production and reduced cell viability. Re-expression of siRNA-resistant hnRNPL reversed the increases in UGGAA RNA and PPR and rescued cell viability. In postmortem SCA31 cerebella, nuclear hnRNPL immunoreactivity appeared reduced in a subset of Purkinje cells. These findings identify a key determinant of PPR translation initiation and reveal hnRNPL-dependent regulation of repeat RNA abundance.

## Introduction

Nucleotide repeat expansions underlie a diverse group of neurodegenerative disorders, in which repeat RNAs and repeat-derived proteins can exert toxic effects. Understanding how these pathogenic molecular species are generated and regulated is fundamental to elucidating disease mechanisms and developing targeted therapies (Malik *et al*, 2021). Spinocerebellar ataxia type 31 (SCA31) is a late-onset, autosomal dominant disorder reported predominantly in Japan and other East Asian countries. It is characterized by slowly progressive, relatively pure cerebellar ataxia and marked Purkinje cell degeneration (Ishikawa, 2023; Ishikawa & Nagai, 2019; Nakamura *et al*, 2017; Sato *et al*, 2009). SCA31 is caused by a 2.5–3.8-kb complex pentanucleotide repeat insertion at chromosome 16q22.1 comprising (TGGAA)_n_, (TAGAA)_n_, (TAAAA)_n_, and (TAAAATAGAA)_n_. The disease-specific TGGAA repeat is considered important for pathogenicity, and insertion length is inversely correlated with age at onset (Sato *et al*., 2009).

Bidirectional transcription adds complexity because complementary transcripts can differ in structure, protein interactions, translational potential, and toxicity (Batra *et al*, 2010; Mori *et al*, 2013b; Zhang & Ashizawa, 2017). The SCA31 insertion lies within an intronic region shared by the oppositely transcribed *BEAN1* and *TK2* genes (Sato *et al*., 2009). Thus, this locus produces UGGAA-containing RNA in the *BEAN1* direction and complementary UUCCA-containing RNA in the *TK2* direction, potentially generating distinct pathogenic molecular species from a single locus.

Most studies of the molecular mechanisms of SCA31 have focused on *BEAN1*-direction transcripts. UGGAA-containing RNA forms abnormal nuclear foci in Purkinje cells of patients with SCA31, and the introduction of TGGAA repeats into cellular models induces both RNA foci and cytotoxicity (Niimi *et al*, 2013). In *Drosophila*, expression of expanded TGGAA repeats causes neurodegeneration in a repeat length- and expression level-dependent manner, accompanied by RNA foci and a pentapeptide repeat protein (PPR) composed of Trp-Asn-Gly-Met-Glu (WNGME) units. PPR-positive aggregates are also present in the brains of patients with SCA31 (Ishiguro *et al*, 2017). TDP-43, FUS, and hnRNPA2B1 bind expanded UGGAA RNA and act as RNA chaperones to suppress foci formation, PPR production, and toxicity (Ishiguro *et al*, 2021; Ishiguro *et al*., 2017). Together, these findings indicate that both repeat RNA and its protein products contribute to SCA31 pathogenesis and that RNA-binding proteins (RBPs) can modulate their pathogenic effects.

Despite the importance of PPR production in SCA31 pathogenesis, the mechanism of translation initiation underlying SCA31 PPR production remains unresolved. Translation of the SCA31 UGGAA repeat sequence in any of the three reading frames can generate the same repeating WNGME motif, albeit with different offsets. The repeat also periodically generates AUG codons, but whether PPR production initiates at an AUG within or adjacent to the repeat, through repeat-associated non-AUG (RAN) translation (Mori *et al*., 2013b; Zu *et al*, 2011), or through a combination of these remains unclear. Given the potential toxicity of WNGME PPR, defining its reading frame and translation initiation site is important for understanding SCA31 pathogenesis and informing therapeutic strategies.

In contrast to the *BEAN1*-direction transcript, the pathogenic potential of *TK2*-direction repeat RNA remains poorly understood. Early neuropathological studies did not clearly detect *TK2*-direction RNA foci in SCA31 cerebella (Sato *et al*., 2009). Because *TK2* encodes a mitochondrial thymidine kinase required for mitochondrial DNA maintenance, loss of TK2 function has been considered a candidate disease mechanism. However, the abundances of canonical *TK2* transcripts and an extended *TK2* transcript spanning the repeat-containing region (*TK2-EXT*), as well as TK2 protein levels and mitochondrial COX I expression, are preserved in SCA31 cerebella, arguing against TK2 loss of function as a major pathogenic mechanism (Aoki *et al*, 2023). These findings do not, however, exclude a toxic gain-of-function mechanism mediated by UUCCA RNA. Whether expanded UUCCA repeat expression causes cytotoxicity or produces repeat-derived proteins remains unclear.

Here, we investigated the pathogenic effects of repeat transcripts produced in both transcriptional directions and examined the sequence requirements for PPR production from *BEAN1*-direction UGGAA repeat RNA. We show that efficient PPR production depends on an AUG spanning the 5′ UGGAA repeat boundary and that disruption of this AUG reduces PPR production and attenuates cytotoxicity. We also demonstrate that *TK2*-direction UUCCA repeat expression induces cytotoxicity without detectable repeat-derived proteins. We further identify hnRNPL as a regulator of SCA31 repeat RNA abundance in both transcriptional directions and of PPR production in the *BEAN1*-direction model. Finally, we examine hnRNPL immunoreactivity in postmortem cerebellar tissue from patients with SCA31 and controls.

## Results

### SCA31 repeat transcripts from the two directions exert distinct cellular effects

To characterize the cellular effects associated with the two transcriptional directions of the SCA31 repeat insertion, we established expression constructs containing the repeat tracts and their flanking sequences in either the *TK2* or *BEAN1* direction.

We first examined the less-characterized *TK2*-direction transcript. The *TK2*-direction construct contained the expanded (TTCCA)79 repeat tract or a corresponding repeat-minus control, (TTCCA)0 (Fig. 1A). Translation of the UUCCA repeat is predicted to generate an FHSIP pentapeptide motif, with different offsets in the three reading frames (Fig. 1B). A distinct epitope tag was assigned to each frame, and upstream stop codons were present in all three frames (Fig. 1C). Following transfection into HeLa cells, no repeat-derived protein was detected by immunoblotting in any tested frame, although correspondingly tagged *C9orf72* poly-GA positive controls produced detectable signals through RAN translation (Fig. 1D).

**Figure 1.**
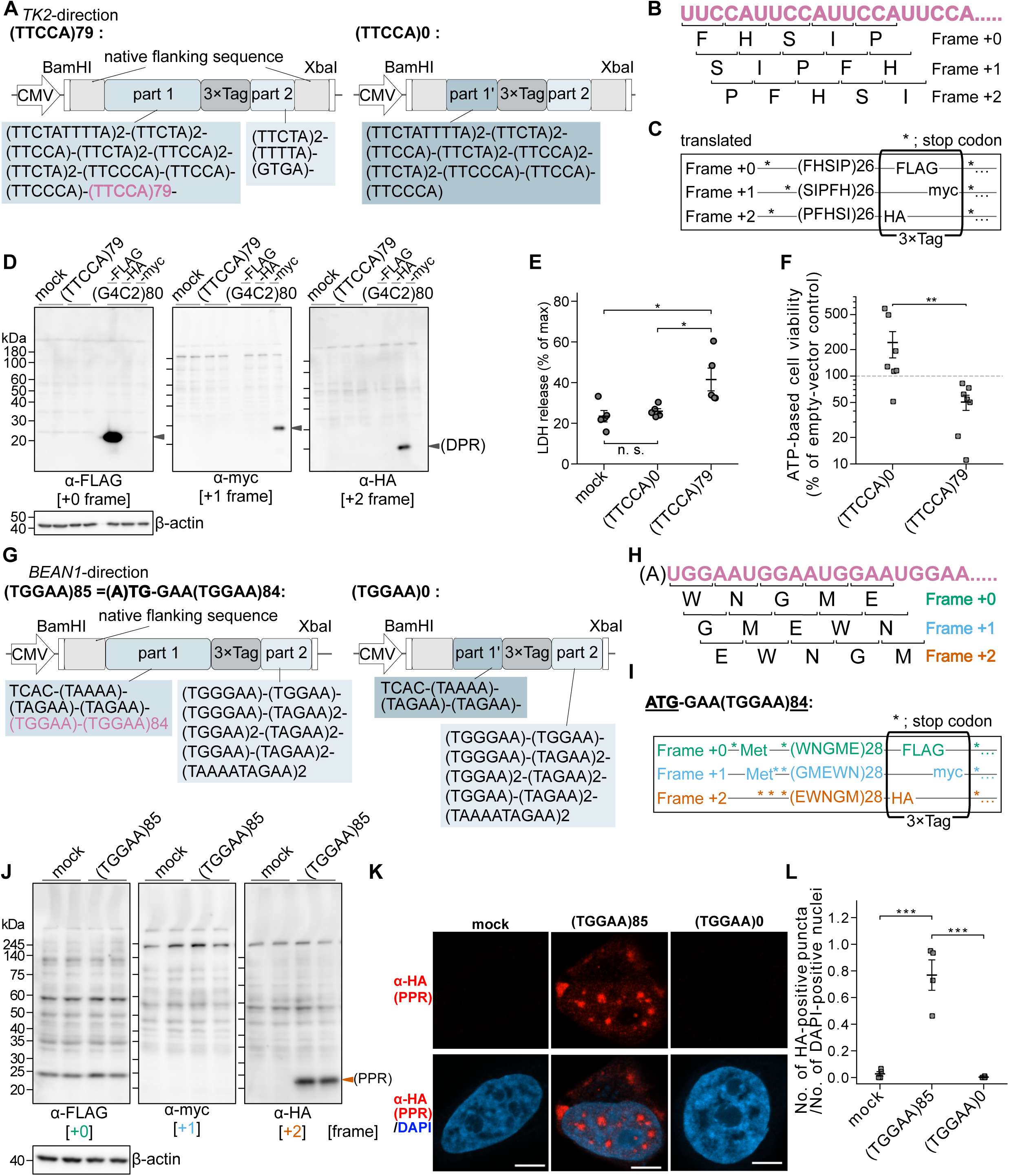
SCA31 repeat transcripts from the two directions exert distinct cellular effects. (A) CMV-driven *TK2*-direction expression constructs containing the expanded (TTCCA)79 repeat tract or the corresponding repeat-minus (TTCCA)0 control, with flanking sequences and three-frame epitope tags; mock indicates empty vector. (B) Predicted repeat-derived FHSIP pentapeptide motif in three shifted reading frames. (C) Predicted translation products and downstream FLAG, myc and HA tags; asterisks indicate upstream stop codons. (D) Immunoblotting for repeat-derived products from all three tagged frames. Correspondingly tagged *C9orf72* (GGGGCC)80 constructs expressing poly-GA dipeptide repeat proteins (DPRs) served as positive controls (Mori *et al*., 2016); β-actin was used as a loading control. (E,F) LDH release (E) and ATP-based cell viability (F) in HeLa cells transfected with the indicated *TK2*-direction constructs. LDH release was measured 72 hours after medium replacement, which was performed 4 hours after transfection. ATP-based cell viability was measured 72 hours after transfection without medium replacement. LDH release is expressed as a percentage of maximum release control and ATP-based viability as a percentage of the empty-vector control. The dashed line in F indicates 100%. The y-axis is shown on a logarithmic scale. (G) CMV-driven *BEAN1*-direction constructs containing expanded (TGGAA)85 or repeat-minus (TGGAA)0 and the associated flanking repeat motifs, with three epitope-tagged reading frames. (H) Repeating WNGME motif encoded in the three reading frames, differing in offset. (I) Predicted products and upstream stop codons for the corresponding tagged reading frames. (J) Immunoblotting of FLAG-, myc- and HA-tagged products from the *BEAN1*-direction constructs; a detectable PPR-sized band is present in the HA-tagged +2 frame. β-actin served as the loading control. (K) Immunofluorescence of HA-tagged PPR (red) and DAPI-stained nuclei (blue), with overview images in Fig. EV1C. Scale bars, 5 μm. (L) Number of HA-positive PPR puncta per DAPI-positive nucleus; three non-overlapping 3 × 3 tile-scanned regions were pooled within each independent experiment. Individual values and mean ± SEM are shown: n = 5 for E, n = 7 for F, and n=4 for L. E and L were analyzed using one-way randomized-block ANOVA (block = independent experiment) followed by Tukey’s multiple-comparisons test; F was analyzed using a paired two-tailed Student’s t-test on log-transformed values. Adjusted P values for E: (TTCCA)79 versus mock, 0.0151; (TTCCA)0 versus mock, 0.8722; (TTCCA)79 versus (TTCCA)0, 0.0310. For F, P = 0.0092. Adjusted P values for L: mock versus (TGGAA)0, 0.96251; mock versus (TGGAA)85, 0.00050; (TGGAA)0 versus (TGGAA)85, 0.00042. *P < 0.05; **P < 0.01; ***P < 0.001; n.s., not significant.

We next assessed whether the expanded *TK2*-direction repeat affects cell viability despite the absence of detectable repeat-derived proteins. Expression of (TTCCA)79 increased lactate dehydrogenase (LDH) release compared with mock and (TTCCA)0 controls at 72 hours (Fig. 1E), with a consistent increase at 48 hours (Fig. EV1A). An ATP-based assay independently showed reduced cell viability after expression of the expanded repeat (Fig. 1F). Thus, *TK2*-direction repeat expression caused cytotoxicity without detectable repeat-derived protein production under the experimental conditions tested. These findings are compatible with an RNA-associated toxic effect.

We then examined *BEAN1*-direction UGGAA repeat RNA, which has been reported to produce WNGME PPR (Ishiguro *et al*., 2017). The *BEAN1*-direction construct contained an expanded (TGGAA)85 tract together with disease-associated flanking repeat motifs used in previous studies (Niimi *et al*., 2013; Sato *et al*., 2009); a repeat-minus construct was included as a control (Fig. 1G). Although all three reading frames can encode the same WNGME motif with different offsets (Fig. 1H), each frame is distinguished by its upstream stop codon and downstream epitope tag arrangement (Fig. 1I). Immunoblotting detected PPR of the expected size only in the HA-tagged +2 frame, whereas repeat-derived products in the other tagged frames were below the detection limit (Fig. 1J). Immunofluorescence showed HA-positive PPR puncta in nuclear and perinuclear/cytoplasmic regions of cells expressing (TGGAA)85 (Fig. 1K; overview images in Fig. EV1C). Quantification confirmed an increase in PPR-positive puncta per DAPI-positive nucleus relative to mock and (TGGAA)0 controls (Fig. 1L).

Together, these observations demonstrate distinct detectable cellular outputs from SCA31 repeat constructs expressed in opposite directions: the *BEAN1*-direction repeat produces PPR from a defined tagged reading frame, whereas *TK2*-direction repeat expression causes cytotoxicity without detectable repeat-derived proteins.

### Detectable PPR production depends on the 5′ repeat-boundary AUG

We next investigated the sequence requirements for PPR production and its relationship to cytotoxicity. Although SCA31 PPR production has been reported, the sequence elements required for its initiation remain incompletely characterized. The UGGAA repeat contains multiple candidate AUG codons, including a junctional AUG at the 5′ repeat boundary formed by the terminal A of the upstream flanking sequence and the first UG of the repeat tract (Fig. 2A). To examine the importance of this boundary codon, we generated a mutant in which the corresponding ATG was replaced with CCG. During mutant construction, the repeat tract contracted, and the longest mutant recovered contained 65 repeats, whereas the parental construct contained 85 repeats. Because this repeat-number difference also altered the frame-to-tag relationship, the corresponding PPR-producing frame was evaluated using anti-HA for the original construct and anti-myc for the CCG mutant (Fig. 2A).

**Figure 2.**
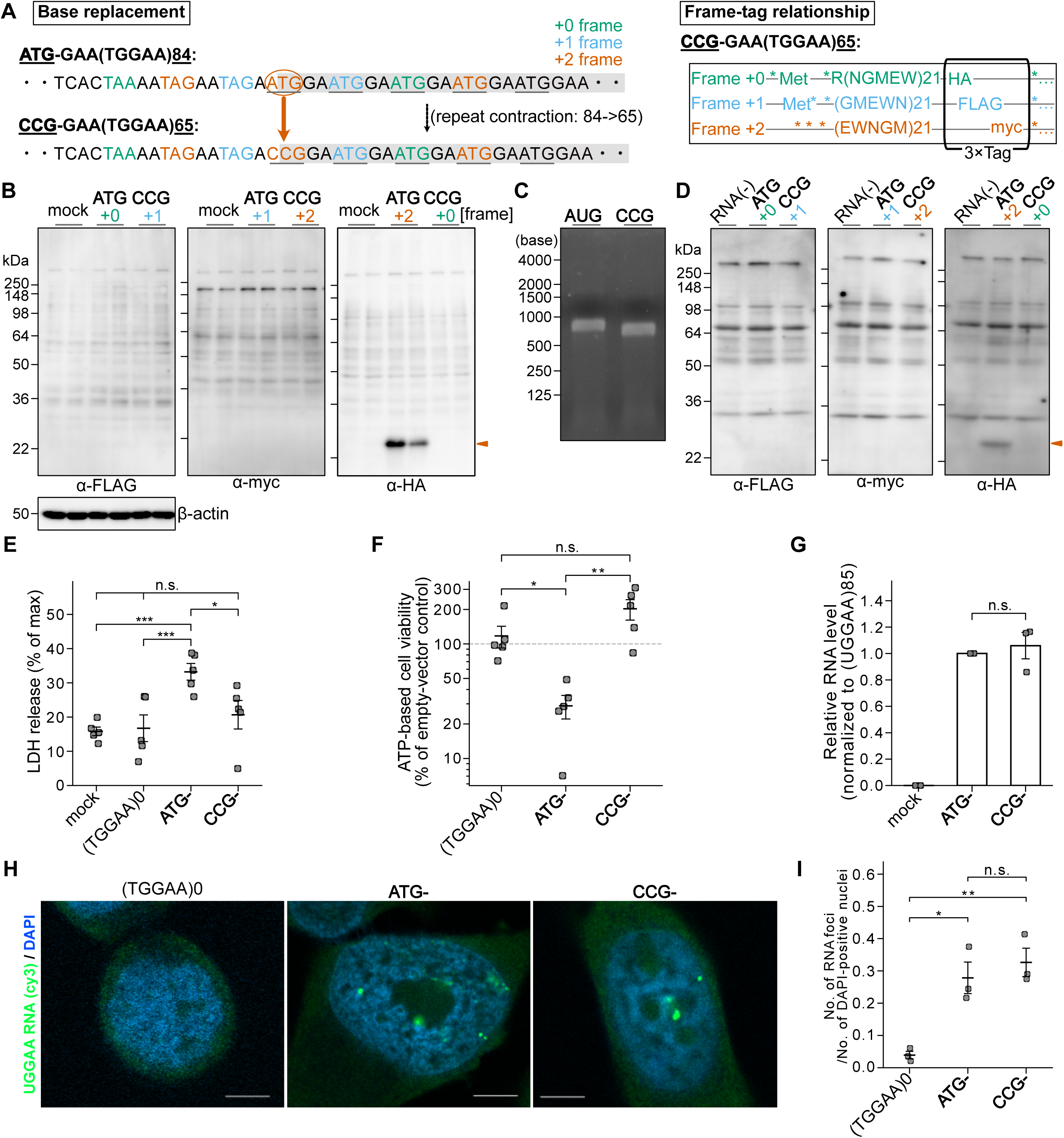
Disruption of the 5′ repeat-boundary AUG attenuates PPR-associated cytotoxicity. (A) Schematic representation of the ATG-to-CCG substitution at the 5′ boundary of the *BEAN1*-direction repeat. The ATG comprises the terminal A of the preceding sequence and the first TG of the repeat tract. The original construct contains 85 TGGAA repeats and the mutant contains 65 repeats as a result of repeat contraction during mutant preparation; frame-to-tag relationships are indicated. (B) Immunoblotting using FLAG, myc and HA antibodies in HeLa cells expressing the original and CCG-mutant constructs, with β-actin loading controls. Because repeat contraction changed the frame-to-tag relationship, the relevant comparison is anti-HA for the original construct versus anti-myc for the CCG mutant. (C) Denaturing gel electrophoresis of capped and polyadenylated RNAs used for cell-free translation. (D) Immunoblotting of products translated from original or CCG-mutant RNA templates in rabbit reticulocyte lysate; RNA(−) is the reaction without an added template. (E,F) LDH release (E) and ATP-based cell viability (F) were assessed in HeLa cells transfected with empty vector (mock), (TGGAA)0, ATG, or CCG. For E, the medium was replaced 4 hours after transfection, and LDH release was measured 72 hours after medium replacement. For F, ATP-based cell viability was measured 72 hours after transfection without medium replacement. ATG denotes the original (TGGAA)85 construct, CCG the boundary-codon mutant and (TGGAA)0 the repeat-minus control. LDH release is expressed as a percentage of maximum release control, and ATP-based viability as a percentage of the empty-vector control. The y-axis is shown on a logarithmic scale. (G) RT-qPCR quantification of repeat reporter RNA normalized to β-actin and expressed relative to the original ATG construct. (H) Representative RNA FISH images of HeLa cells expressing the repeat-minus (TGGAA)0 construct, the original ATG-containing (TGGAA)85 construct, or the CCG mutant. UGGAA repeat RNA was detected using a Cy3-labeled probe (green), and nuclei were counterstained with DAPI (blue). (I) Blinded manual quantification of Cy3-positive RNA foci normalized to the number of manually counted DAPI-positive nuclei. Individual values and mean ± SEM are shown: n = 5 for E and F and n = 3 for G, I. E was analyzed using one-way randomized-block ANOVA with Tukey’s test, F using randomized-block ANOVA on log-transformed values with Tukey’s test, G using a paired two-tailed Student’s t-test, and I using one-way randomized-block ANOVA on square-root-transformed values with Tukey’s test. Tukey-adjusted P values for E: mock versus ATG, 0.000352; (TGGAA)0 versus ATG, 0.000537; ATG versus CCG, 0.0126; (TGGAA)0 versus CCG, 0.395; mock versus CCG, 0.290; (TGGAA)0 versus mock, 0.996. For F: ATG versus (TGGAA)0, 0.0412; ATG versus CCG, 0.0053; (TGGAA)0 versus CCG, 0.2427. For G: ATG versus CCG, 0.6146. For I: (TGGAA)0 versus ATG, 0.0156; (TGGAA)0 versus CCG, 0.00992; ATG versus CCG, 0.783. *P < 0.05; **P < 0.01; ***P < 0.001; n.s., not significant. Scale bars, 5 μm.

In transfected HeLa cells, substitution of the boundary ATG with CCG eliminated detectable PPR, and no compensatory repeat-derived signal was observed in the alternative tagged frames despite the presence of internal ATG codons (Fig. 2B). To determine whether this finding could be reproduced in a cell-free system, capped and polyadenylated RNAs were generated from the original and mutant templates, and their integrity was confirmed by denaturing electrophoresis (Fig. 2C). Translation in rabbit reticulocyte lysate yielded detectable PPR from the original RNA but not from the CCG mutant in the tested frames (Fig. 2D). Together, these results identify the 5′ repeat-boundary AUG as a key determinant of efficient PPR production in both cellular and cell-free systems.

### Disruption of the 5′ repeat-boundary AUG attenuates PPR-associated cytotoxicity

We next examined whether the reduced PPR production following boundary-codon substitution was accompanied by changes in cellular toxicity. HeLa cells expressing the original ATG-containing (TGGAA)85 construct showed increased LDH release compared with the repeat-minus control, whereas cells expressing the CCG mutant showed attenuated LDH release (Fig. 2E). The difference was also observed at the earlier 48 hours endpoint (Fig. EV1B). Consistently, ATP-based cell viability was reduced following expression of the original construct but was relatively preserved in cells expressing the CCG mutant (Fig. 2F).

To assess whether the reductions in PPR production and cytotoxicity could reflect lower mutant transcript abundance, we measured reporter-derived RNA abundance by RT-qPCR. No significant difference in steady-state repeat RNA levels was observed between the original and mutant constructs (Fig. 2G). RNA FISH using a Cy3-labeled repeat-complementary probe further revealed RNA foci in cells expressing either the original ATG-containing construct or the CCG mutant (Fig. 2H). Quantification showed that both repeat-containing constructs produced more RNA foci per DAPI-positive nucleus than the repeat-minus control, with no significant difference between the ATG-containing and CCG mutant constructs (Fig. 2I).

Thus, loss of detectable PPR after disruption of the 5′ repeat-boundary AUG was associated with reduced cytotoxicity without significant changes in steady-state repeat RNA levels or RNA foci abundance. These findings support a contribution of PPR production to *BEAN1*-direction repeat-associated cellular injury.

### RNA pulldown identifies hnRNPK and hnRNPL as regulators of *TK2*-direction UUCCA repeat RNA abundance

In addition to characterizing PPR production, we sought to identify RBPs that interact with *TK2*-direction UUCCA repeat RNA and may influence its cellular effects. We prepared biotinylated (UUCCA)20 RNA and a control (AAAACC)17 RNA by *in vitro* transcription for RNA pulldown (Fig. 3A). Probe sizes were verified by denaturing electrophoresis, and biotin labeling was assessed by avidin-HRP dot blotting of serial dilutions (Fig. EV2A, B). Biotinylated RNA probes were immobilized on streptavidin magnetic beads and incubated with HEK293 cell lysates (Fig. 3A). Bound proteins were recovered by stepwise NaCl elution, separated by SDS-PAGE and visualized by silver staining (Fig. 3B). Seven bands enriched in the UUCCA-repeat-probe condition were excised for LC-MS/MS analysis (Fig. 3C, Table EV3). The identified candidates included hnRNPK and hnRNPL as well as several other RNA-associated proteins. To explore the role of these candidate RBPs in *TK2*-direction repeat RNA regulation, we depleted the corresponding genes using siRNAs in HeLa cells expressing the (TTCCA)79 reporter and quantified UUCCA RNA by RT-qPCR. Among the candidates tested, depletion of hnRNPK or hnRNPL significantly increased UUCCA repeat RNA abundance (Fig. 3D). These changes were reproduced with independent siRNAs targeting hnRNPK or hnRNPL (Fig. EV3A-D). Immunoblotting confirmed that hnRNPK and hnRNPL were recovered in the UUCCA RNA pulldown fraction, whereas β-actin was not detected and served as a negative control (Fig. 3E, EV2C). Together, these results indicate that hnRNPK and hnRNPL associate with UUCCA repeat RNA and negatively regulate its steady-state abundance in our model.

**Figure 3.**
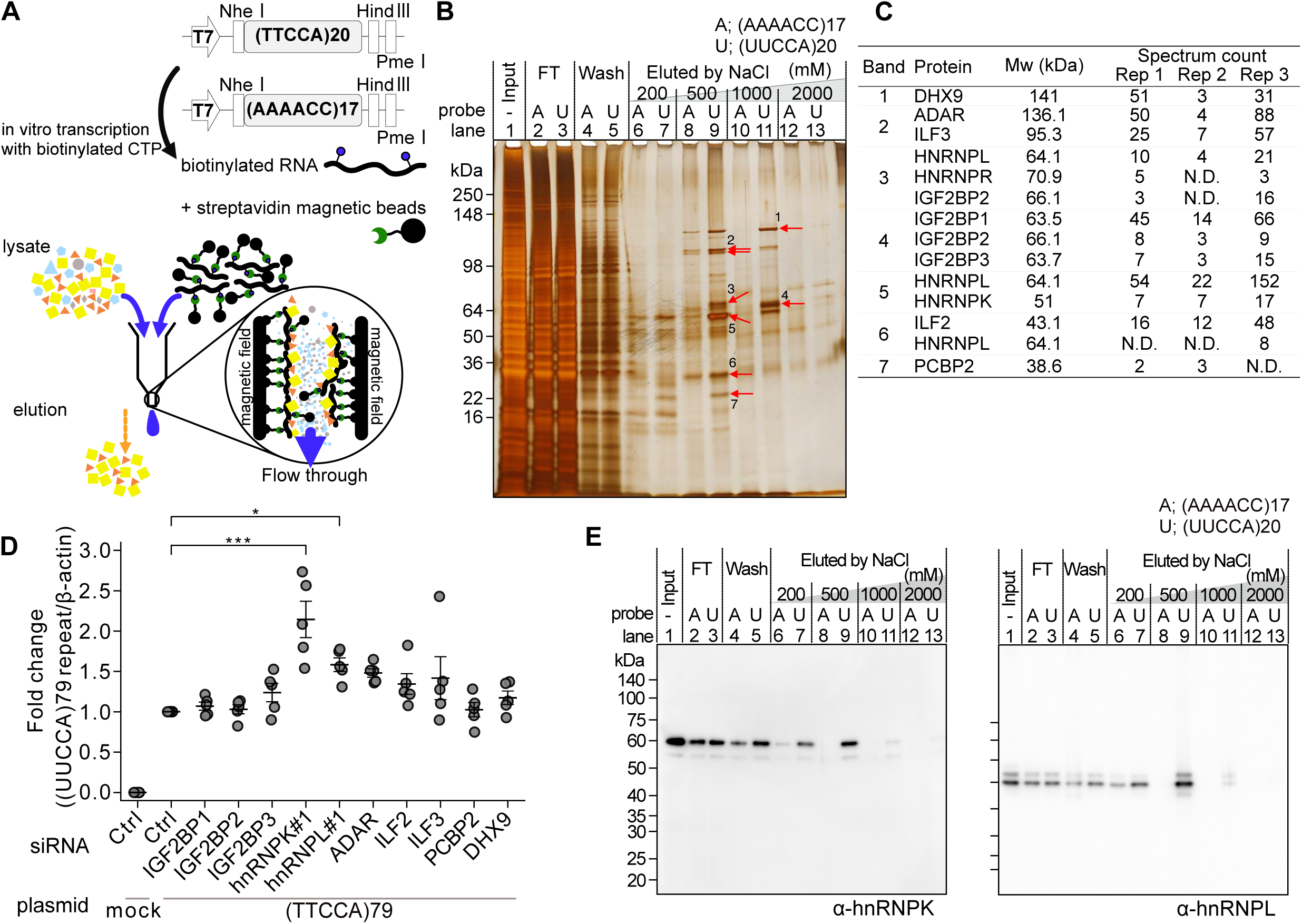
Identification of RNA-binding proteins associated with *TK2*-direction UUCCA repeat RNA. (A) Schematic of RNA pulldown using biotinylated (UUCCA)20 repeat RNA (U) or (AAAACC)17 control RNA (A) and HEK293-derived lysates, followed by stepwise NaCl elution. (B) Silver staining of proteins recovered in the input, flow-through (FT), wash and sequential NaCl-elution fractions. Seven numbered bands enriched in the UUCCA RNA pulldown were excised for LC–MS/MS. (C) Candidate proteins identified by LC–MS/MS, with molecular weights (Mw) and exclusive spectral counts from three independent experiments; N.D., not detected. (D) RT-qPCR screening of UUCCA reporter RNA after siRNA-mediated depletion of candidate RBPs in HeLa cells expressing the (TTCCA)79 construct. RNA levels were normalized to β-actin and expressed relative to the non-targeting control siRNA. (E) Immunoblotting for hnRNPK and hnRNPL in fractions recovered after pulldown with the indicated RNA probes. β-actin control blots are shown in Fig. EV2C. Individual values and mean ± SEM are shown in D (n = 5 independent experiments). D was analyzed using one-way randomized-block ANOVA (block = independent experiment), followed by Dunnett’s comparisons against control siRNA. Adjusted P values: hnRNPK, 2.31 × 10^-6^; hnRNPL, 0.0257. *P < 0.05; ***P < 0.001.

We next investigated whether hnRNPK or hnRNPL was visibly enriched in *TK2*-direction repeat RNA foci, as RBP sequestration has been implicated in repeat expansion disorders. Combined RNA fluorescence in situ hybridization (RNA FISH) and immunofluorescence detected UUCCA repeat-probe-positive signals in cells expressing (TTCCA)79, but neither hnRNPK nor hnRNPL showed prominent focal enrichment or redistribution under the conditions examined (Fig. EV4). Thus, their association with UUCCA RNA and regulation of its steady-state abundance were not accompanied by detectable sequestration into visible RNA foci. Whether either protein contributes to UUCCA-induced cytotoxicity remains unresolved.

### hnRNPL regulates SCA31 repeat RNA abundance and associated phenotypes

Having identified hnRNPK and hnRNPL as regulators of *TK2*-direction UUCCA RNA abundance (Fig. 3D), we next asked whether these RBPs also affect *BEAN1*-direction UGGAA repeat RNA abundance and PPR production. We quantified UGGAA reporter RNA following siRNA-mediated depletion of candidate proteins. Knockdown of several candidates, including hnRNPK and hnRNPL, increased steady-state UGGAA RNA abundance (Fig. 4A). To examine the association of these proteins with UGGAA RNA, we performed an independent pulldown using biotinylated (UGGAA)20 RNA and a (AAAACC)17 control RNA (Fig. EV2D,E). hnRNPL was enriched in the UGGAA repeat RNA pulldown fraction (Fig. 4B left), whereas hnRNPK showed no comparable enrichment under the same conditions (Fig. 4B right, EV2F). The increase in UGGAA RNA following hnRNPK knockdown may therefore reflect an indirect effect. In contrast, hnRNPL associated with UGGAA RNA and limited its steady-state accumulation.

**Figure 4.**
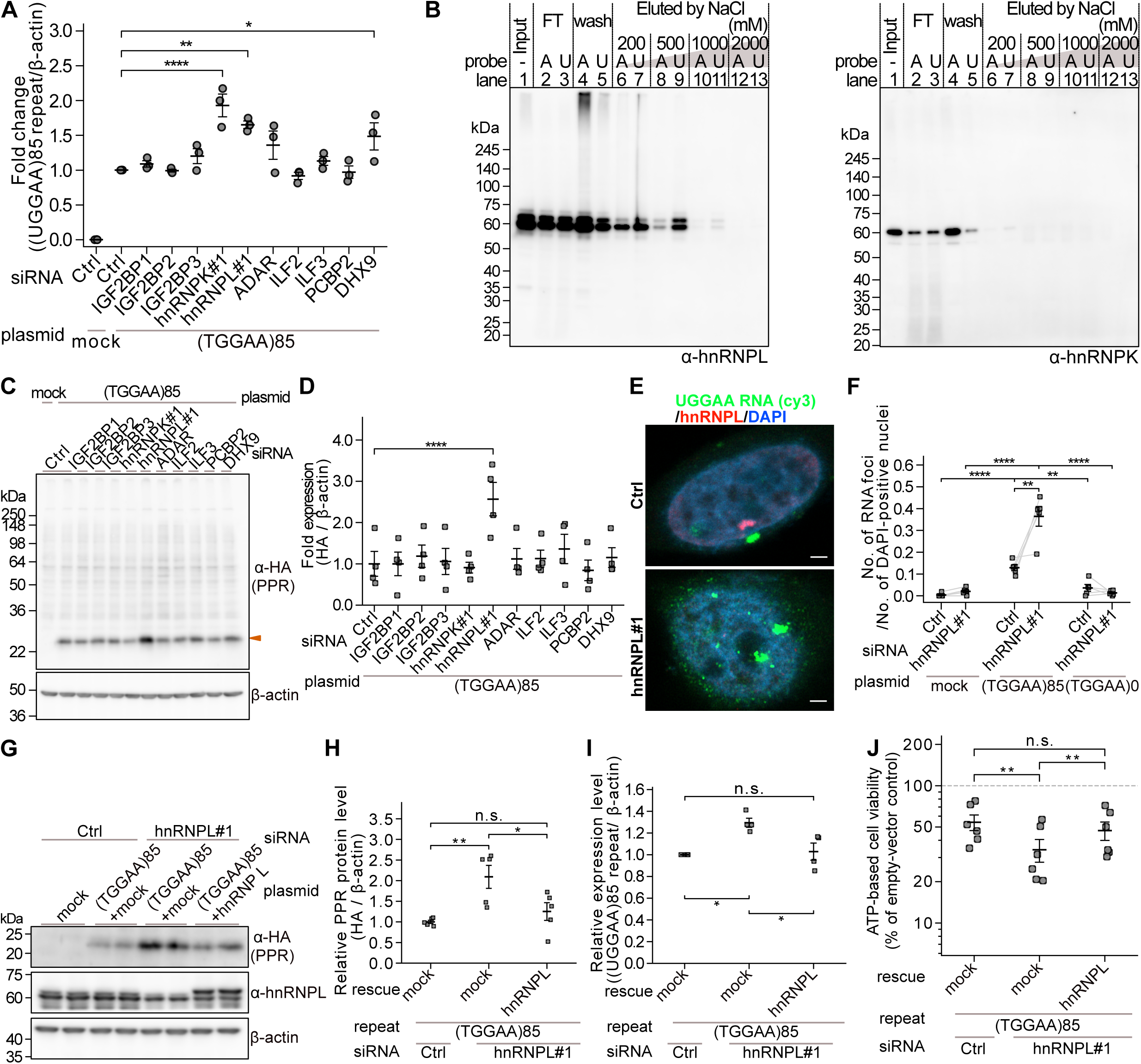
RNA-binding proteins regulate *BEAN1*-direction UGGAA repeat RNA and associated phenotypes. (A) RT-qPCR screening of *BEAN1*-direction UGGAA reporter RNA after siRNA-mediated depletion of candidate RBPs in HeLa cells expressing (TGGAA)85; values were normalized to β-actin and expressed relative to the non-targeting control siRNA. (B) Immunoblotting for hnRNPL (left) and hnRNPK (right) following pulldown with biotinylated (UGGAA)20 repeat RNA (U) or (AAAACC)17 control RNA (A), followed by stepwise NaCl elution; β-actin controls are shown in Fig. EV2F. (C,D) Representative anti-HA PPR immunoblot (C) and densitometric quantification normalized to β-actin (D) after candidate-protein depletion. (E) Representative combined UGGAA RNA FISH (Cy3, green) and hnRNPL immunofluorescence (red) under control or hnRNPL-knockdown conditions, with DAPI-stained nuclei (blue); wider-field images are shown in Fig. EV5. Scale bars, 2 μm. (F) Number of Cy3-positive RNA foci per DAPI-positive nucleus across six construct-by-siRNA conditions. (G–I) Rescue with siRNA-resistant hnRNPL: representative PPR and hnRNPL immunoblots (G), PPR quantification (H), and RT-qPCR quantification of UGGAA reporter RNA (I). Total transfected plasmid DNA was maintained using empty vector. (J) ATP-based cell viability after hnRNPL depletion and rescue in HeLa cells expressing the *BEAN1*-direction (TGGAA)85 construct. The y-axis is shown on a logarithmic scale. Individual values and mean ± SEM are shown: n = 3 (A), n = 4 (D,I), n = 5 (F,H), and n = 6 (J) independent experiments. A and D: one-way randomized-block ANOVA (block = independent experiment) with Dunnett’s comparisons against control siRNA. Adjusted P values for A: DHX9, 0.0253; hnRNPK, 1.86 × 10^-5^; hnRNPL, 0.00194. For D: hnRNPL versus control, 9.86 × 10^-7^. F: one-way randomized-block ANOVA on square-root-transformed values, treating the six construct-by-siRNA combinations as one group factor, followed by Tukey’s test. Adjusted P values for F: si-Ctrl + mock versus si-Ctrl + (TGGAA)85, 2.99 × 10^-5^; si-Ctrl + (TGGAA)0 versus si-Ctrl + (TGGAA)85, 0.0104; si-hnRNPL#1 + mock versus si-hnRNPL#1 + (TGGAA)85, 1.27 × 10^-7^; si-hnRNPL#1 + (TGGAA)85 versus si-hnRNPL#1 + (TGGAA)0, 5.40 × 10^-8^; si-Ctrl + (TGGAA)85 versus si-hnRNPL#1 + (TGGAA)85, 0.00141. H and I: randomized-block ANOVA followed by Tukey’s test. Adjusted P values for H (PPR rescue): knockdown versus control, 0.00306; rescue versus control, 0.526; rescue versus knockdown, 0.0136. For I (RNA rescue): knockdown versus control, 0.0112; rescue versus control, 0.983; rescue versus knockdown, 0.0143. J: randomized-block ANOVA on log-transformed values followed by Tukey’s test. Adjusted P values for J (ATP rescue): knockdown versus control, 0.0026; rescue versus knockdown, 0.0010; rescue versus control, 0.1665. *P < 0.05; **P < 0.01; ***P < 0.001; ****P < 0.0001; n.s., not significant.

We next examined PPR production following depletion of the candidate RBPs. hnRNPL knockdown significantly increased the PPR levels, whereas changes in RNA abundance after depletion of other candidates did not consistently parallel changes in PPR production (Fig. 4C, D). To determine whether increased repeat RNA abundance was accompanied by greater accumulation of RNA foci, we performed RNA FISH combined with hnRNPL immunofluorescence. hnRNPL depletion increased the number of Cy3-positive RNA foci in (TGGAA)85-expressing cells (Fig. 4E; wider-field images in Fig. EV5). Quantification of RNA foci per DAPI-positive nucleus confirmed this increase (Fig. 4F).

We next tested the specificity of hnRNPL-dependent changes in PPR and UGGAA RNA levels by re-expressing siRNA-resistant hnRNPL. Re-expression of hnRNPL reversed the increase in PPR caused by hnRNPL depletion (Fig. 4G, H), and similarly reduced the elevated UGGAA RNA abundance (Fig. 4I). These findings support hnRNPL-dependent regulation of both repeat RNA abundance and PPR production. hnRNPL knockdown increased PPR but did not significantly alter EGFP protein abundance, arguing against a generalized effect on plasmid-driven protein expression (Fig. EV3E–G).

Finally, we examined whether hnRNPL depletion affected cellular viability in the *BEAN1*-direction repeat-expressing model. hnRNPL knockdown reduced ATP-based cell viability, whereas re-expression of siRNA-resistant hnRNPL restored viability relative to knockdown alone (Fig. 4J). These findings associate hnRNPL-dependent changes in UGGAA RNA and PPR abundance with a cellular phenotype in this model. Together, these findings identify hnRNPL as a regulator of steady-state repeat RNA abundance in both transcriptional directions, as well as PPR production, RNA foci, and viability in the *BEAN1*-direction model.

### hnRNPL immunoreactivity in control and SCA31 cerebella

We next performed immunohistochemistry for hnRNPL on cerebellar sections from patients with SCA31 and controls. In control specimens, most neuronal types across the three cerebellar cortical layers (molecular, Purkinje cell (black arrows), and granular layers) showed moderate to strong nuclear immunoreactivity (Fig. 5A). Purkinje cell nuclei showed clearly discernible immunoreactivity (Fig. 5B, black arrow). In SCA31 cerebellar cortices, hnRNPL immunoreactivity in the molecular and granular layers appeared comparable to that in controls (Fig. 5C). However, nuclear hnRNPL immunoreactivity appeared weaker in some Purkinje cells (Fig. 5D) but was preserved in others (Fig. 5E). These observations suggest reduced nuclear hnRNPL immunoreactivity in a subset of SCA31 Purkinje cells.

**Figure 5.**
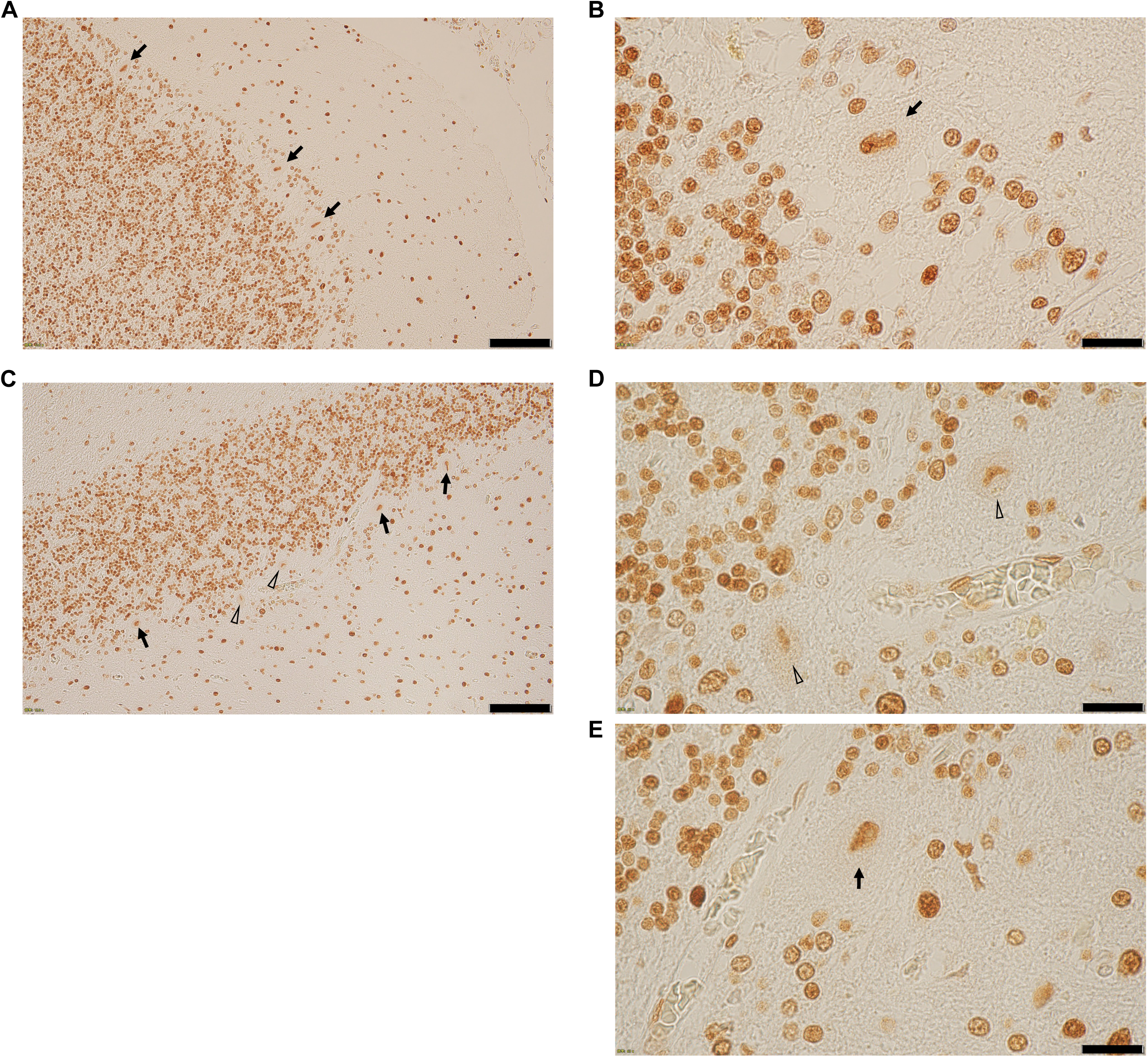
hnRNPL immunohistochemistry in postmortem cerebellar tissue from controls and patients with SCA31. (A, B) hnRNPL immunohistochemistry in cerebellar tissue from a control individual. Immunoreactivity in control Purkinje cell nuclei (arrows) is comparable to that in other neurons in the granular and molecular layers. (C–E) hnRNPL immunohistochemistry in cerebellar tissue from a patient with SCA31. At low magnification (C), five Purkinje cells are visible, of which two (open arrowheads) show weaker nuclear immunoreactivity than the other three (arrows). The contrast between nuclear and cytoplasmic immunoreactivity is less apparent in the Purkinje cells indicated by open arrowheads (D), whereas it is pronounced in the cells indicated by arrows (E). Scale bars: 100 μm (A, C), 20 μm (B, D, E).

## Discussion

Our study identifies the AUG spanning the 5′ UGGAA repeat boundary as a key determinant of SCA31 pentapeptide repeat protein (PPR) production. Despite the presence of multiple internal AUG codons, substitution of this AUG with CCG abolished detectable PPR in both cellular and cell-free translation systems. Loss of detectable PPR was accompanied by reduced lactate dehydrogenase release and preservation of ATP-based cell viability without a detectable reduction in repeat RNA abundance, supporting a contribution of PPR to cellular injury in our model. The *TK2*-direction UUCCA repeat also induced cytotoxicity without detectable repeat-derived protein production. Beyond these findings, we identified hnRNPL as a regulator of steady-state repeat RNA abundance in both directions and of PPR production and cell viability in the *BEAN1*-direction model. In human SCA31 cerebella, nuclear hnRNPL immunoreactivity appeared reduced in a subset of Purkinje cells.

### PPR production depends on the AUG spanning the 5′ UGGAA repeat boundary

A central question in SCA31 has been how UGGAA repeat RNA produces PPR (Ishiguro *et al*., 2017). Expanded repeats in other disorders can undergo repeat-associated non-AUG (RAN) translation, with initiation influenced by flanking sequences, RNA structure, and ribosomal scanning (Gotoh *et al*, 2024; Kearse *et al*, 2016; Tabet *et al*, 2018; Zu *et al*., 2011). SCA31 presents an additional ambiguity because the repeating UGGAA sequence itself periodically generates AUG codons. Thus, although PPR production from SCA31 repeat RNA has been demonstrated previously (Ishiguro *et al*., 2017), it remained unclear whether translation initiates at a specific AUG, at one or more internal AUGs, or even through a non-AUG mechanism or through a combination of these mechanisms. Substitution of this junctional AUG with CCG abolished detectable PPR in both cells and cell-free translation assays despite the presence of multiple internal AUG codons. This AUG is formed by the terminal A of the upstream flanking sequence and the first UG of the UGGAA repeat. The inability of internal AUGs to sustain detectable PPR production after disruption of this codon indicates that efficient translation depends strongly on the local sequence context at the 5′ UGGAA repeat boundary.

Why internal AUG codons fail to sustain detectable PPR production remains unclear. AUG recognition is highly influenced by surrounding sequence context (Kozak, 1986). Notably, the internal AUGs within the UGGAA repeat contain guanosines at both the −3 and +4 positions, two major determinants of efficient AUG recognition. The dependence on the junctional AUG despite these favorable sequence features may reflect additional factors, including its position within the transcript or the effects of higher-order repeat RNA structures on ribosomal scanning and the accessibility of internal AUGs (Kearse *et al*., 2016; Tabet *et al*., 2018). Although our findings support a key role for this junctional AUG in efficient PPR production, the possible effects of the ATG-to-CCG substitution on local RNA structure warrant further investigation.

The functional importance of individual initiation codons may vary among repeat expansion disorders. In *C9orf72*-associated FTD/ALS, upstream AUG codons mediate translation of antisense repeat-derived proteins, with poly(proline-arginine) production depending on a single AUG and poly(proline-glycine) (poly-PG) production exhibiting functional redundancy among three AUG codons (Boivin *et al*, 2020; Sonobe *et al*, 2023). By contrast, the multiple internal AUGs in the SCA31 repeat tract were insufficient to sustain detectable PPR production following disruption of the junctional AUG in our models. Recent evidence that disruption of a CUG initiation codon ameliorates disease phenotypes in models of *C9orf72*-associated FTD/ALS without reducing repeat RNA abundance further highlights the therapeutic relevance of targeting translation initiation (Jiang *et al*, 2026). Defining critical initiation sites in repeat-containing RNAs may therefore facilitate the development of strategies to selectively suppress pathogenic repeat-derived proteins.

### Distinct cytotoxic effects of bidirectional repeat transcripts

Previous SCA31 studies have largely focused on *BEAN1*-direction UGGAA RNA because RNA foci and PPR deposits are observed in patient Purkinje cells, and expression of expanded UGGAA repeats induces neurodegeneration in experimental models (Ishiguro *et al*., 2017; Niimi *et al*., 2013; Sato *et al*., 2009; Shibata *et al*, 2021). However, the SCA31 repeat insertion is transcribed in both directions, raising the possibility that the resulting transcripts contribute to cellular injury through different molecular outputs.

In the *BEAN1* direction, loss of detectable PPR following substitution of this AUG with CCG was accompanied by reduced LDH release and preservation of cellular ATP levels without a significant change in steady-state repeat RNA abundance. These findings support a contribution of PPR to *BEAN1*-direction cytotoxicity, consistent with PPR deposits in patient Purkinje cells and the relationship between PPR abundance and neurodegeneration in *Drosophila* models (Ishiguro *et al*., 2017). Nevertheless, they do not exclude additional toxicity mediated by UGGAA RNA itself, which forms foci and interacts with RBPs including TDP-43, FUS, and hnRNPA2B1 (Ishiguro *et al*., 2017). The molecular basis of PPR-associated toxicity remains unresolved. PPR assemblies may interfere with proteostasis, organelle function, or nuclear homeostasis, but whether visible PPR-positive puncta represent the toxic molecular species has not been established. Whether PPR production initiated from this AUG also occurs in patient Purkinje cells remains to be determined.

In contrast, expression of *TK2*-direction repeats caused cytotoxicity without detectable repeat-derived protein from any of the three tagged reading frames. This finding is compatible with an RNA-associated toxic mechanism but does not establish its molecular basis. The association of hnRNPK with UUCCA RNA is of interest in light of SCA10, in which expanded AUUCU repeat RNA interacts with hnRNPK and disrupts its physiological function (White *et al*, 2010). However, we did not observe prominent enrichment of hnRNPK or hnRNPL in UUCCA RNA foci, and our data do not establish that RBP dysfunction mediates UUCCA-induced cytotoxicity. Thus, the two transcriptional directions show distinct detectable pathogenic outputs in our cellular models: PPR production contributes to *BEAN1*-direction injury, whereas the mechanism of *TK2*-direction toxicity remains unresolved.

### hnRNPL regulates repeat RNA abundance in both transcriptional directions

Our data further identify hnRNPL as a regulator of the abundance of both *TK2*-direction UUCCA and *BEAN1*-direction UGGAA repeat RNAs. hnRNPL depletion increased *TK2*-direction UUCCA repeat RNA and also increased *BEAN1*-direction UGGAA repeat RNA, RNA foci, and PPR production. Re-expression of siRNA-resistant hnRNPL reversed the increases in UGGAA repeat RNA and PPR, supporting the specificity of this effect. Importantly, hnRNPL depletion also reduced cellular viability in cells expressing the UGGAA repeat, and this effect was reversed by hnRNPL re-expression, linking hnRNPL-dependent repeat RNA regulation to a cellular phenotype.

hnRNPL is a multifunctional nuclear protein involved in RNA processing and chromatin-associated regulation (Fei *et al*, 2017; Mannen *et al*, 2016; Qin *et al*, 2025; Zhao *et al*, 2019). It binds UNC13A RNA and suppresses cryptic exon inclusion following TDP-43 depletion, highlighting its potential relevance to TDP-43-associated neurodegeneration in ALS and FTD (Koike *et al*, 2023).

Despite its effect on repeat RNA abundance, hnRNPL did not show prominent enrichment in RNA foci or substantial redistribution after repeat expression. This suggests that its regulatory activity may occur outside microscopically detectable foci, potentially through interactions with more dynamic RNA-protein complexes. Such complexes could influence RNA processing, nuclear retention, degradation, or availability for translation without accumulating in visible structures. Steady-state RNA abundance measured by RT-qPCR reflects the balance of RNA production and removal, and our data do not distinguish which of these processes is altered by hnRNPL depletion. The rescue by siRNA-resistant hnRNPL supports the specificity of the knockdown effect, while the lack of a comparable increase in CMV-driven GFP expression argues against a general increase in transgene expression.

RBP-dependent regulation of repeat RNA abundance has precedent in other repeat expansion disorders. In *C9orf72* models, reduced hnRNPA3 increases repeat RNA, RNA foci, and dipeptide repeat products, whereas hnRNPA3-associated complexes promote repeat RNA turnover (Kawabe *et al*, 2020; Mori *et al*, 2016; Nihei *et al*, 2020; Taminato *et al*, 2023; Uozumi *et al*, 2024). These observations provide a conceptual parallel for hnRNPL-dependent regulation in SCA31, although the underlying mechanisms need not be identical.

The different effects of hnRNPK and hnRNPL suggest that bulk repeat RNA abundance alone may not necessarily determine PPR production. hnRNPK depletion increased UGGAA RNA abundance without a comparable increase in PPR, whereas hnRNPL depletion increased both. hnRNPK and hnRNPL may therefore affect distinct RNA populations or pathways, including RNA species that differ in localization or translational competence.

Immunohistochemistry further showed reduced nuclear hnRNPL immunoreactivity in a subset of SCA31 Purkinje cells, whereas nuclear staining was preserved in others. This observation complements our cellular findings that hnRNPL depletion increases UGGAA repeat RNA and PPR abundance and reduces cell viability. If the reduced immunoreactivity reflects diminished nuclear hnRNPL availability, it could impair the regulation of repeat RNA abundance and thereby increase neuronal vulnerability. Given its regulatory effects on both UGGAA and UUCCA repeat RNAs, therapeutic modulation of hnRNPL expression or activity could provide a means of targeting both transcriptional directions of the SCA31 repeat insertion. Whether enhancing hnRNPL function can mitigate repeat-associated toxicity without compromising its physiological roles warrants further investigation.

### Limitations and implications

Several limitations should be noted. First, interpretation of the RNA FISH data requires caution because the short repeat-complementary probe may also detect endogenous repeat-containing RNAs, including HSATIII transcripts (Ninomiya *et al*, 2021; Shibata *et al*., 2021). Although matched controls support a repeat-dependent increase in RNA foci, the transcript origin of individual foci cannot be definitively assigned. Second, the original ATG-containing and CCG-mutant constructs differed in repeat length, which may also influence PPR production and cytotoxicity. Third, although hnRNPL regulated repeat RNA abundance and PPR levels, its potential effects on PPR translation initiation were not examined. Fourth, although reduced nuclear hnRNPL immunoreactivity was observed in a subset of SCA31 Purkinje cells, the extent of hnRNPL reduction and its functional consequences remain to be determined. Whether this alteration precedes or follows Purkinje cell degeneration remains unresolved. Finally, whether the mechanisms identified in our cellular models operate in disease-relevant neuronal populations, particularly Purkinje cells, remains to be determined.

Despite these limitations, our findings identify the AUG spanning the 5′ UGGAA repeat boundary as a key determinant of SCA31 PPR production and support a contribution of PPR to cellular injury. We also reveal hnRNPL-dependent regulation of repeat RNA abundance in both transcriptional directions. Together with the altered hnRNPL immunoreactivity in patient Purkinje cells, these findings provide new insight into the molecular pathogenesis of SCA31.

## Materials and Methods

### Cell culture

HeLa cells were used for all experiments unless otherwise indicated. HEK293 cells were used for preparation of whole-cell lysates in the RNA-binding protein pulldown assay. Cells were obtained from ATCC (American Type Culture Collection) and were maintained in Dulbecco’s modified Eagle’s medium (DMEM; Gibco) supplemented with 10% (v/v) fetal bovine serum (FBS) and 1% (v/v) penicillin–streptomycin.

### Plasmids

CMV promoter-driven SCA31 repeat expression vectors were constructed using the pcDNA3.1(+) vector (Invitrogen). *BEAN1*-direction constructs contained the endogenous 5′ flanking sequence, the SCA31 repeat sequence including (TGGAA)85, associated repeat motifs contained (TAGAA), (TAAAA), (TAAAATAGAA), and an artificial three-frame tag region (Fig. 1G). *TK2*-direction constructs contained the native flanking sequence, the disease-associated flanking sequence, the (TTCCA)79 repeat and an artificial three-frame tag region (Fig. 1A). The repeat-containing fragments were designed in-house, synthesized by GenScript, and cloned into the BamHI/XbaI sites of pcDNA3.1(+). Repeat-deletion control constructs, (TGGAA)0 or (TTCCA)0, lacking disease-associated (TGGAA)85 or (TTCCA)79, as well as empty pcDNA3.1(+), were used as controls. As positive controls for RAN translation-dependent DPR production, three (GGGGCC)80 repeat constructs expressing poly-GA fused to FLAG, HA, or myc tags were used (Mori *et al*., 2016).

For RNA pulldown assays, short repeat-containing fragments were cloned into the NheI/HindIII sites of pcDNA3.1(+). The *TK2*-direction pulldown constructs contained either (TTCCA)20 or the control (AAAACC)17, which was previously described (Nihei *et al*., 2020). The *BEAN1*-direction pulldown constructs contained either (TGGAA)20 or the control (AAAACC)17.

To examine the translation initiation site, an ATG-to-CCG mutant of the *BEAN1*-direction construct was generated by substituting the ATG codon spanning the 5′ TGGAA repeat boundary with CCG. For rescue experiments, siRNA-resistant hnRNPL and hnRNPK expression constructs were generated by introducing silent mutations into the corresponding siRNA target sequences within the open reading frames.

All plasmids were verified by Sanger sequencing. Detailed construct information is provided in Table EV1.

### Plasmid transfection

Cells were seeded one day before transfection. On the following day, cells were transfected with plasmid DNA at a final concentration of 1 ng/μL using Lipofectamine LTX and PLUS Reagent (Thermo Fisher Scientific). Six hours after transfection, the medium was replaced, and cells were incubated overnight.

### siRNA-mediated knockdown and plasmid transfection

siRNAs targeting individual RNA binding proteins (Table EV2) and a non-targeting control siRNA were obtained from Dharmacon. For siRNA experiments using 24-well plates, cells were reverse-transfected with 10 pmol siRNA per well (1μL of a 10 μM stock solution) using Lipofectamine RNAiMAX (Thermo Fisher Scientific) in Opti-MEM (Gibco). After overnight incubation, plasmids were transfected using Lipofectamine LTX with PLUS Reagent in Opti-MEM. A total of 0.5 μg plasmid DNA per well was used unless otherwise indicated. For rescue experiments, 0.3 μg repeat expression plasmid and 0.15 μg rescue plasmid were co-transfected. Cells were harvested for RT-qPCR and immunoblotting or fixed for immunofluorescence and RNA FISH 24 hours after plasmid transfection.

### Western blotting

Cells were washed with PBS, lysed in RIPA buffer supplemented with protease inhibitor cocktail (Sigma-Aldrich), and sonicated using a Bioruptor (Sonic Bio Co.) for 10 min. Lysates were mixed with Laemmli sample buffer and heated at 100 °C for 10 min. Equal amounts of lysate were then separated on 12% polyacrylamide gels by SDS-PAGE and transferred to PVDF membranes. Membranes were blocked with 0.2% iBlock (Applied Biosystems) in TBS-T (TBS with 0.5% Tween20) for 1 hour at room temperature and incubated with primary antibodies (FLAG (2368; Cell Signaling Technology, 1:1,000), myc (9E10, sc-40; Santa Cruz Biotechnology, 1:1,000), HA (3F10, 12158167001; Roche, 1:500), hnRNPL (4D11, sc-32317; Santa Cruz Biotechnology, 1:1,000), hnRNPK (D-6, sc-28380; Santa Cruz Biotechnology, 1:5,000), or GFP (B-2, sc-9996; Santa Cruz Biotechnology, 1:500)) overnight at 4 °C. After washing with TBS-T, membranes were incubated with HRP-conjugated secondary antibodies (HRP-Conjugated Goat anti-Rabbit IgG (H+L)(W4011; Promega, 1:20000), HRP-Conjugated Goat anti-Mouse IgG (H+L)(W4021; Promega, 1:10000), and HRP-Conjugated Goat anti-Rat IgG (H+L)(SA00001-15; Proteintech, 1:1000)) for 1 hour at room temperature. Immunoreactive bands were visualized using ECL Western Blotting Detection Reagents (Cytiva), imaged using Amersham Imager 680 (GE Healthcare), and quantified using Fiji (ImageJ version 1.54p, National Institutes of Health, USA). Protein levels were normalized to β-actin (AC-74, A5316; Sigma-Aldrich, 1:1,000).

### Reverse transcription quantitative PCR (RT-qPCR)

Total RNA was isolated using the RNeasy and QIAshredder kits (QIAGEN) according to the manufacturer’s instructions. RNA samples were treated with TURBO DNA-free kit (Invitrogen) to minimize residual plasmid DNA contamination. One microgram of total RNA was reverse-transcribed using M-MLV Reverse Transcriptase (Promega) with oligo(dT)_12-18_ primer and random hexamers (Invitrogen). RT-qPCR was performed using a QuantStudio 6 pro (Thermo Fisher Scientific) with THUNDERBIRD Probe qPCR Mix (TOYOBO). For repeat reporter assays, primers and probes were designed against the artificial 3′ tag region downstream of the repeat in order to selectively quantify reporter-derived repeat transcripts.

Primers and probes were designed for 3′ TAG region of (TGGAA) repeat constructs (*BEAN1* direction repeat TAG primer), 3′ TAG region of (TTCCA) repeat constructs (*TK2* direction repeat TAG primer), and EGFP. *BEAN1* direction repeat TAG, primer 1: CCA TTC CAT TCC CAG CAG AT, primer 2: CCA TAC GAC GTC CCA GAC TA, probe /56-FAM/CGC TCG ACT/ZEN/ACA AAG ACG ACG ACG/3IABkFQ/. *TK2* direction repeat TAG, primer 1: CAG ACT ACG CTC GAC TAC AAA G, primer 2: AAG ATC ACG TCA CTG CAC TC, probe /56-FAM/ACT CAT CTC /ZEN/AGA AGA GGA TCT GCT TCT /3IABkFQ/. EGFP, primer 1: GCA CAA GCT GGA GTA CAA CTA, primer 2: TGT TGT GGC GGA TCT <u>TGA</u> A, probe/56-FAM/AG CAG AAG A/Zen/A CGG CAT CAA GGT GA/3IABkFQ/ (Mori *et al*., 2016). The primer/probe set for human ACTB (β-actin), Hs.PT.39a.22214847 (IDT) was used. Each sample was paired with no RT controls showing < 1/2^10^ (ΔCT >10) signal when compared with reverse transcribed samples, thus excluding contamination of plasmid DNA–derived signal. Each biological sample was analyzed in triplicate. Signals of repeat RNA were normalized to β-actin according to the ΔΔCT method.

### *In vitro* transcription and preparation of RNA probes

5′-Capped, polyadenylated repeat RNAs were prepared from linearized T7-driven plasmids encoding (TGGAA)85 or the ATG-to-CCG mutant (TGGAA)65 based on a previously described protocol for C9ORF72 repeat RNA with minor modifications (Green *et al*, 2017; Mori *et al*, 2021). Transcription was performed with the HiScribe T7 High Yield RNA Synthesis Kit and 3′-O-Me-m7G(5′)ppp(5′)G cap analog (both New England Biolabs; cap analog:GTP, 4:1) at 37 °C for 2 hours. RNA was treated with RQ1 RNase-Free DNase (Promega; 37 °C, 15 min), polyadenylated with *E. coli* Poly(A) Polymerase (New England Biolabs; 37 °C, 30 min), and purified using the RNA Clean & Concentrator-25 Kit (Zymo Research). Concentrations were estimated from absorbance at 260 nm (NanoDrop OneC; Thermo Fisher Scientific) and sequence-specific nucleotide composition. Integrity was assessed by 1.5 % agarose-2.2 M formaldehyde gel electrophoresis using an RNA Ladder (0.125–6.0 kb; Nippon Gene).

For pulldown assays, uncapped, non-polyadenylated RNAs were transcribed from linearized T7-driven plasmids encoding (TTCCA)20, (TGGAA)20, or (AAAACC)17 using the RiboMAX Large Scale RNA Production System-T7 (Promega) based on a previously described protocol (Nihei *et al*., 2020). Biotin-14-CTP (Invitrogen) or 3′-Biotin-GTP (New England Biolabs) was included at a CTP or GTP: biotinylated nucleotide ratio of 5:1. Following DNase treatment, RNA was purified by phenol/chloroform extraction according to the manufacturer’s instructions, quantified using a NanoDrop OneC, and assessed by denaturing gel electrophoresis as above.

Biotinylation efficiency was assessed by spotting 1 µL aliquots of fivefold serial dilutions of each probe (10 pmol–3.2 fmol) onto Amersham Hybond-N+ nylon membranes (0.45-µm pore size; Cytiva). Membranes were dried (10 min), washed with 2× SSC (2 × 1 min), blocked with I-Block (30 min), and incubated with avidin-HRP (1:1,000 in I-Block; 1 hour). After washing with 2× SSC, signals were detected using ECL reagent and imaged with an Amersham Imager 680.

### *In vitro* translation assay

*In vitro* translation was performed using Flexi Rabbit Reticulocyte Lysate System (Promega) as previously described (Mori *et al*., 2021). Briefly, translation reactions of 100 ng of capped RNA template were performed in the presence of 100 mM KCl, 0.5 mM MgOAc, 10 μM minus leucine and 10 μM minus cysteine amino acid mixtures, 1 U/μL of murine RNase inhibitor (New England Biolabs), and 30% rabbit reticulocyte lysate. Each reaction was performed in a total volume of 20 μL at 30 °C for 30 min. After the reaction, samples were treated with 10 μg (=1.0 μL) RNase (Sigma-Aldrich) at 30 °C for 5 min. Translation products were analyzed by western blotting using antibodies against FLAG, c-myc, and HA.

### RNA-binding protein pulldown assay

Biotinylated RNA pulldown was performed as previously described (Mori *et al*, 2013a) with minor modifications. HEK293 cells grown to 80–95% confluence in 15-cm dishes were collected by scraping in 4 mL ice-cold PBS and centrifuged at 800 rpm for 3 min at 4 °C. Cell pellets were lysed in RIPA buffer on ice, sonicated, and centrifuged at 8,000 rpm for 15 min at 4 °C. The supernatants were collected, and protein concentrations were determined by BCA assay (TaKaRa; BCA protein assay kit). Lysates were precleared twice with heparin-agarose type I (Sigma-Aldrich) and streptavidin agarose resin (Thermo Fisher Scientific) in protein binding buffer (10% glycerol, 10mM HEPES, 50mM KCl, 1U/ml RNase inhibitor, 0.15 μg/ml yeast tRNA, 1mM EDTA, 1mMDTT, and 0.5% Triton X-100 in DEPC water) for 1 hour at 4 °C with gentle end-over-end rotation.

Biotinylated RNA probes were immobilized on µMACS streptavidin MicroBeads (Miltenyi Biotec) by incubation for 1 hour at room temperature. The RNA-bead complexes were then incubated with precleared lysates for 1 hour at 4 °C with rotation. The binding reactions were applied to equilibrated µMACS columns (Miltenyi Biotec), washed with protein binding buffer, and sequentially eluted with protein binding buffer containing 200, 500, 1,000, or 2,000 mM NaCl. Eluted proteins were precipitated with trichloroacetic acid, washed with acetone, dried, and stored at −80℃. Eluted proteins were subjected to SDS-PAGE followed by western blotting and/or silver staining.

### SDS-PAGE and silver staining

Proteins eluted from RNA pulldown beads were mixed with Laemmli sample buffer, heated at 65 °C for 15 min and 100 °C for 5 min, and loaded onto a Novex 10% Tris-Glycine Plus WedgeWell gel (Thermo Fisher Scientific). Samples were electrophoresed. The gel was then processed for silver staining using a Silver Stain MS Kit (FUJIFILM Wako Pure Chemical Corporation) following the manufacturer’s protocol. Protein bands of interest were excised for mass spectrometry or further analysis.

### Mass spectrometry

Peptides were analyzed using a Vanquish Neo liquid chromatography system coupled to an Orbitrap Exploris 480 mass spectrometer (Thermo Fisher Scientific).

MS data were processed using Mascot Distiller version 2.8 (Matrix Science), and database searches were performed using Mascot version 2.8.2 (Matrix Science) against the Swiss-Prot *Homo sapiens* database (SwissProt_2024_02 for the first experiment and SwissProt_2024_03 for the second and third experiments). Searches assumed trypsin digestion with a maximum of one missed cleavage. Carbamidomethylation of cysteine was specified as a fixed modification, whereas oxidation of methionine and deamidation of asparagine and glutamine were specified as variable modifications. The precursor and fragment ion mass tolerances were set to 10 ppm and 0.80 Da, respectively.

Peptide and protein identifications were validated using Scaffold version 4.4.3 (Proteome Software Inc.). Peptide identifications were accepted when Mascot ion scores were >40 and ion scores minus identity scores were >10 and at least two peptides were identified. Exclusive spectrum counts reported by Scaffold were used as the spectral count values and are presented individually for each experiment in Fig. 3C and Table EV3.

### Lactate dehydrogenase (LDH) cytotoxicity assay

Cytotoxicity was quantified using the cytotoxicity LDH assay kit-WST (Dojindo) according to the manufacturer’s instructions. Cells were seeded at 0.8×10^5^ /ml in 24-well plates and subjected to the indicated transfection. Four hours after transfection, the medium was replaced with fresh DMEM supplemented with 1 % FBS. Culture supernatants were collected 48 or 72 hours after medium replacement and incubated with LDH reaction mixture for 30 min at room temperature protected from light. Absorbance was measured at 490 nm using a microplate reader (SpectraMax iD3-SK-D (Molecular DEVICES)). Background absorbance from culture medium alone was subtracted, and LDH release was normalized to the difference between maximum LDH release control (high control) generated by lysis buffer treatment and minimum LDH release control (low control) generated by no transfection condition. Data were expressed as relative LDH release (% of maximum release).

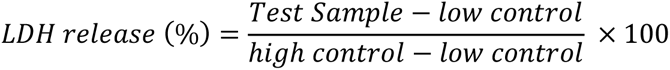

### ATP assay

Intracellular ATP levels were measured using an ATP Assay Kit-Luminescence (Dojindo) according to the manufacturer’s instructions. HeLa cells were seeded in white 96-well cell culture plates at 1.0 × 10^3^ cells per well and transfected on the following day with indicated constructs. Non-transfected cells were included as an additional control. Cells were maintained in DMEM supplemented with 1% FBS and assayed 72 hours after transfection. ATP standard solutions (0–2.5 μmol/L) were prepared by serial dilution in serum-free DMEM. At the time of measurement, 100 μL of Working Solution was added directly to each well containing 100 μL of culture medium without medium removal or washing. The plates were protected from light, mixed on an orbital shaker for 2 min, and incubated at 25°C for 10 min. Luminescence was then measured using a SpectraMax iD3 microplate reader (Molecular Devices). ATP concentrations were calculated from the ATP standard curve.

### RNA fluorescence *in situ* hybridization combined with immunofluorescence

RNA FISH combined with immunofluorescence was performed as described (Mori *et al*., 2016), with modifications. HeLa cells on glass coverslips were washed with PBS, fixed in 4% paraformaldehyde/PBS (15 min, room temperature), and permeabilized with 0.2% Triton X-100/PBS (5 min). After PBS and 2× SSC washes, cells were prehybridized in 40% formamide/2× SSC/2.5% bovine serum albumin (BSA) for 30 min at 58–63 °C (63 °C for the TGGAA probe and 58 °C for the TTCCA probe), then hybridized overnight at 58–63 °C in 40% formamide, 2× SSC, 0.8 mg/mL each tRNA (Roche) and single-stranded salmon sperm DNA (Sigma-Aldrich), 0.16% BSA, 8% dextran sulfate (Sigma-Aldrich), 1.6 mM ribonucleoside vanadyl complex (New England Biolabs), 5 mM EDTA, and 20-40 nM fluorescent oligonucleotide probe. A Cy3-labeled, LNA-modified (TTCCA)4 probe (40 nM) and a FAM-labeled, LNA-modified (TGGAA)4 probe (20 nM) were used to detect *BEAN1*-direction UGGAA and *TK2*-direction UUCCA repeat RNAs, respectively. Coverslips were washed in 40% formamide/0.5× SSC (3 × 30 min, 58–63 °C), then 0.5× SSC (3 × 10 min, room temperature).

After PBS rinsing, cells were blocked in 5% FBS (30 min, room temperature) and incubated overnight at room temperature with primary antibodies in 5% FBS: anti-hnRNPK (D-6, sc-28380), anti-hnRNPL (4D11, sc-32317; both Santa Cruz Biotechnology, 1:500), and anti-HA (3F10, 12158167001; Roche, 1:100). Following three washes in PBS/0.02% Tween 20, cells were incubated with Alexa Fluor Plus 488-or 555-conjugated (anti-mouse and anti-rat) secondary antibodies (Invitrogen) in 5% FBS (1 hour, room temperature). Nuclei were counterstained with 100 ng/ml DAPI (Nacalai Tesque), and coverslips were mounted in ProLong Diamond Antifade Mountant (Invitrogen) and imaged using an LSM980 confocal microscope with ZEN software (Zeiss).

### Image acquisition and RNA foci quantification

Cells subjected to RNA FISH were imaged by tile scanning. After image acquisition, images were assigned anonymized identifiers and randomly reordered using computer-generated randomization. Randomization and relabeling were performed using a custom script for Fig. 2I and by a laboratory member not involved in quantification for Fig. 4F. The correspondence keys were stored separately and were not accessed by the investigator until quantification was completed. DAPI-positive nuclei and Cy3-positive RNA foci were manually counted in each image. The number of RNA foci per nucleus was calculated by dividing the total number of Cy3-positive foci by the number of DAPI-positive nuclei in each image. For Fig. 2I and 4F, one tile-scanned image was quantified per condition in each independent experiment, yielding one value per condition per experiment. Because the number of RNA foci per nucleus was count-derived and included many zero values, the data were square-root transformed prior to statistical analysis. The normality of the model residuals was subsequently assessed.

### Quantification of PPR-positive puncta

For each condition in each independent experiment, three non-overlapping 3 × 3 tile-scanned regions (nine contiguous fields per region; 27 fields in total) were acquired. PPR-positive puncta and DAPI-positive nuclei were quantified and pooled across the three tile-scanned regions, and the number of PPR-positive puncta per nucleus was calculated by dividing the total number of detected puncta by the total number of DAPI-positive nuclei.

### Immunohistochemistry on human postmortem tissue

Cerebellar tissue samples from four control individuals and six patients with SCA31 were analyzed. All brains were obtained at autopsies performed with written consent from the families. The study was approved by the institutional review boards of the participating institutions and was conducted in accordance with the Declaration of Helsinki. Brains were fixed in 10% neutral-buffered formalin, after which tissue samples were embedded in paraffin and prepared for neuropathological examination. Immunohistochemistry was performed as previously described (Ishiguro *et al*, 2010). Antigen retrieval was performed by boiling the sections in 10 mM citrate buffer (pH 7.4) for three 1 min cycles. The sections were then washed in distilled water, treated with 0.3% (v/v) hydrogen peroxide in methanol to quench endogenous peroxidase activity, and blocked with a mixture of normal goat and horse sera for 20 min. Sections were then incubated for two nights at 4 °C with the same anti-hnRNPL antibody used throughout this study (4D11, sc-32317; Santa Cruz Biotechnology, 1:200). The bound primary antibody was detected by sequential incubation with biotinylated anti-mouse IgG (Vector, CA, USA) and an avidin-biotin-peroxidase complex (Vector). Immunoreactivity was visualized using 3,3′-diaminobenzidine in the presence of hydrogen peroxide.

### Statistical analysis

Statistical analyses were performed using R. Data are presented as mean ± SEM unless otherwise indicated. Figures were generated using Python. Normality of model residuals was assessed using the Shapiro–Wilk test. Two-group comparisons were performed using two-tailed paired Student’s t-tests. Comparisons among multiple groups were performed using randomized-block ANOVA, with independent experiments treated as blocks, followed by Dunnett’s or Tukey’s multiple-comparisons tests as appropriate. A p value < 0.05 was considered statistically significant.

## Data availability

No datasets requiring deposition in a public repository were generated in this study. Additional data supporting the findings of this study are available from the corresponding author upon reasonable request.

## Author contributions

Y.Ao. conceived the study, developed the methodology, performed the experiments, analyzed and validated the data, prepared the figures and tables, and wrote the initial draft of the manuscript. R.Uo. contributed to study design and methodology, provided critical scientific and technical guidance, and contributed to data interpretation. S.Ak. provided technical input and contributed to study conceptualization and data interpretation. S.Go., K.Mi., M.Uo., S.Ko., and T.Mi. provided technical input and contributed to data interpretation. H.Sh., Y.Na and K.Is. provided resources. K.Is. performed immunohistochemistry on human tissue specimens. M.Ik. provided resources and research infrastructure. K.Mo. contributed to study conceptualization, supervised the study, administered and coordinated the project, secured funding, guided the preparation of figures and tables, and further developed and revised the manuscript based on the initial draft. All authors reviewed and approved the final manuscript.

## Acknowledgements

We thank Dr. Yuya Kawabe (Minoh Neuropsychiatric Sanatorium). We thank Umihito Nakagawa of the CoMIT Omics Center at The University of Osaka for performing the LC–MS/MS analyses. We thank the members of the Department of Psychiatry, Graduate School of Medicine, The University of Osaka for helpful discussions.

## Funding Sources

This study was supported by the Center for Medical Research and Education, Graduate School of Medicine, The University of Osaka.

YA is supported by JST SPRING, Grant Number JPMJSP2138.

RU by Grant-in-Aid for JSPS Research Fellows JP25KJ1747.

SA by JSPS KAKENHI JP21K15682.

SG by JSPS KAKENHI JP24K23408 and JP25K19078.

KMi by JST SPRING, Grant Number JPMJSP2138.

TM by JP25K23931.

YN by JP20H05927, JP21H02841, JP24H00630, and AMED grant number JP26ek010989.

KI by JSPS KAKENHI 24K10616, Research Group for the Improvement of Medical Standard and Quality of Life of Patients with Ataxia 26FC1012, AMED 26ae0121058h0002 and 26ym0126214h0001.

MI by 25K02592 (MI, KMo.), and AMED grant number JP23bm0804034.

KMo is supported by the JSPS KAKENHI grant numbers JP20H05927 (KMo, YN), JP22K19492; JP24K02382, JP25K22600, JST FOREST Program under grant number JPMJFR200Z; AMED grant number JP23dk0207066; SENSHIN Medical Research Foundation (KMo, TM), The Mochida Memorial Foundation for Medical and Pharmaceutical Research and Takeda Science Foundation.

## Extended View figure legends

**Figure EV1.**
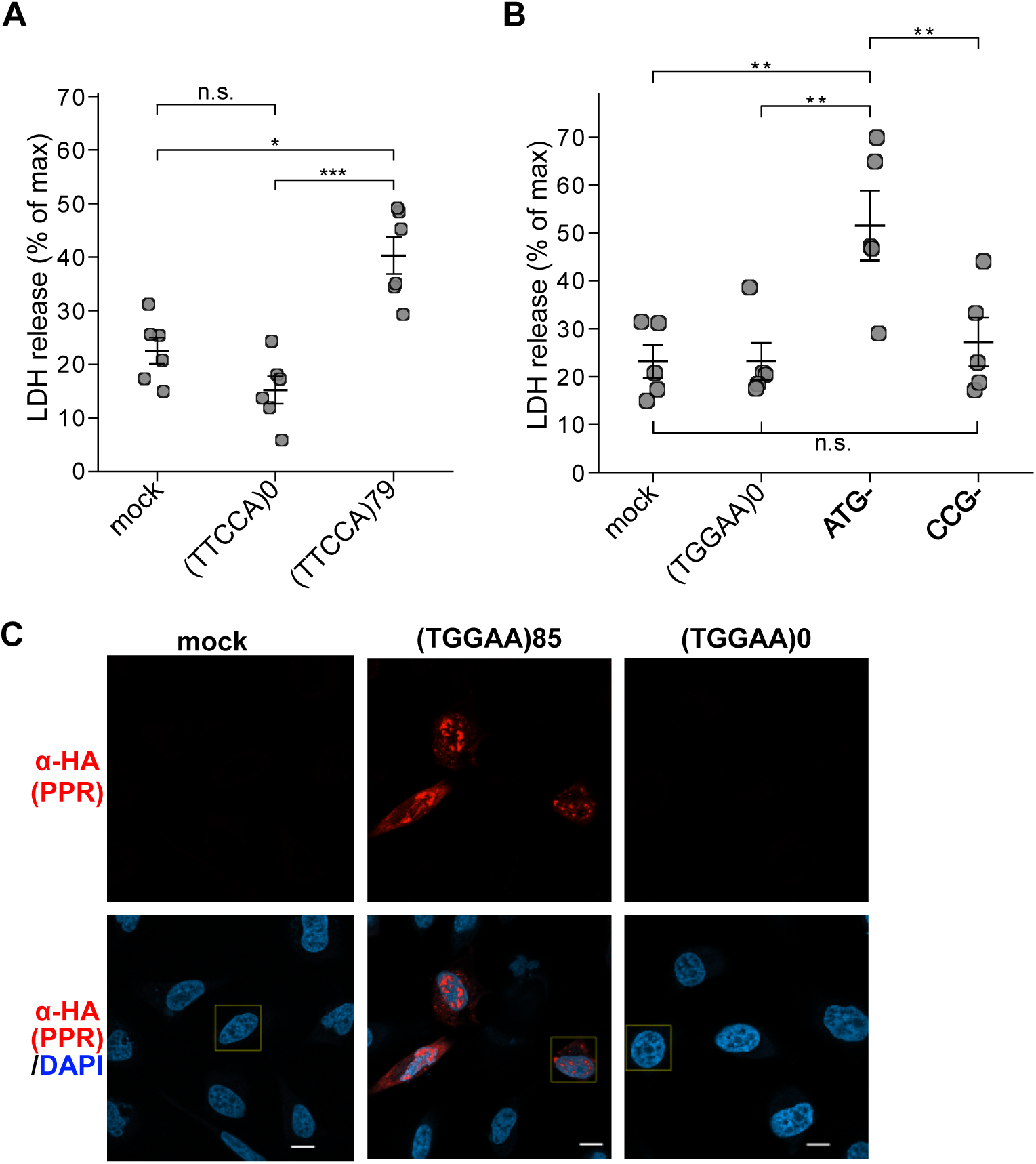
LDH release at 48 hours and wider-field PPR localization in SCA31 repeat models. (A,B) LDH release in HeLa cells at 48 hours after medium replacement with *TK2*-direction constructs (A) or the original *BEAN1*-direction repeat and boundary-codon-mutant constructs (B). LDH release is expressed as a percentage of the maximum release control. Mock, empty vector; (TTCCA)0 and (TGGAA)0, repeat-minus controls; ATG, original (TGGAA)85 construct; CCG, boundary-codon mutant. (C) Wider-field images of *BEAN1*-direction PPR localization. Immunofluorescence in HeLa cells transfected with mock (empty vector), the (TGGAA)85 construct or repeat-minus (TGGAA)0. HA-tagged PPR is shown in red and DAPI-positive nuclei in blue. Yellow boxes indicate regions enlarged in Fig. 1K. Scale bars, 10 μm. Individual values and mean ± SEM are shown (n = 6 for A and n = 5 for B). One-way randomized-block ANOVA with Tukey’s multiple-comparisons test. Adjusted P values for A: (TTCCA)0 versus mock, 0.314; (TTCCA)79 versus mock, 0.0102; (TTCCA)79 versus (TTCCA)0, 0.000977. For B: mock versus (TGGAA)0, 1.000; mock versus CCG, 0.902; CCG versus (TGGAA)0, 0.904; mock versus ATG, 0.00241; (TGGAA)0 versus ATG, 0.00243; ATG versus CCG, 0.00772. *P < 0.05; **P < 0.01; ***P < 0.001; n.s., not significant.

**Figure EV2.**
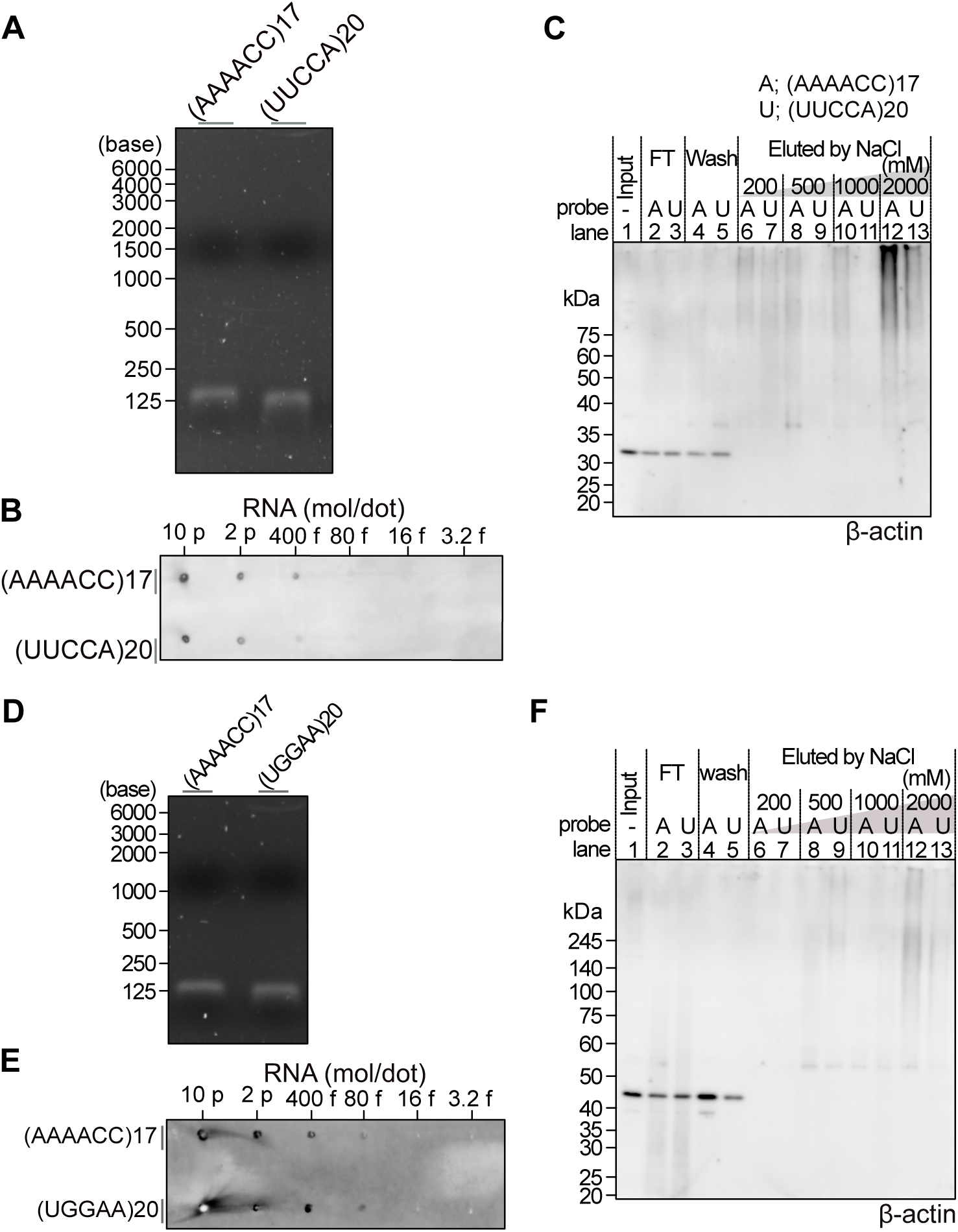
Quality control of biotinylated UUCCA and UGGAA RNA probes and pulldown fractions. (A-C) UUCCA repeat RNA probes and pulldown control. (A) Denaturing gel electrophoresis of the biotinylated (AAAACC)17 control and (UUCCA)20 repeat RNA probes. (B) Avidin-HRP dot blot analysis of serial probe dilutions to assess biotin incorporation; the indicated amounts are in mol per dot. (C) β-actin immunoblot of input, flow-through (FT), wash and stepwise NaCl-eluted fractions from the UUCCA RNA pulldown (200, 500, 1,000 or 2,000 mM NaCl). A, (AAAACC)17 control RNA; U, (UUCCA)20 repeat RNA. The corresponding hnRNPK and hnRNPL blots are shown in Fig. 3E. (D-F) UGGAA repeat RNA probes and pulldown control. (D) Denaturing gel electrophoresis of the biotinylated (AAAACC)17 control and (UGGAA)20 repeat RNA probes. (E) Avidin-HRP dot blot analysis of serial probe dilutions to assess biotin incorporation. (F) β-actin immunoblot of input, flow-through, wash and stepwise NaCl-eluted fractions following UGGAA or control RNA pulldown (200, 500, 1,000 or 2,000 mM NaCl). A, (AAAACC)17 control RNA; U, (UGGAA)20 repeat RNA; FT, flow-through.

**Figure EV3.**
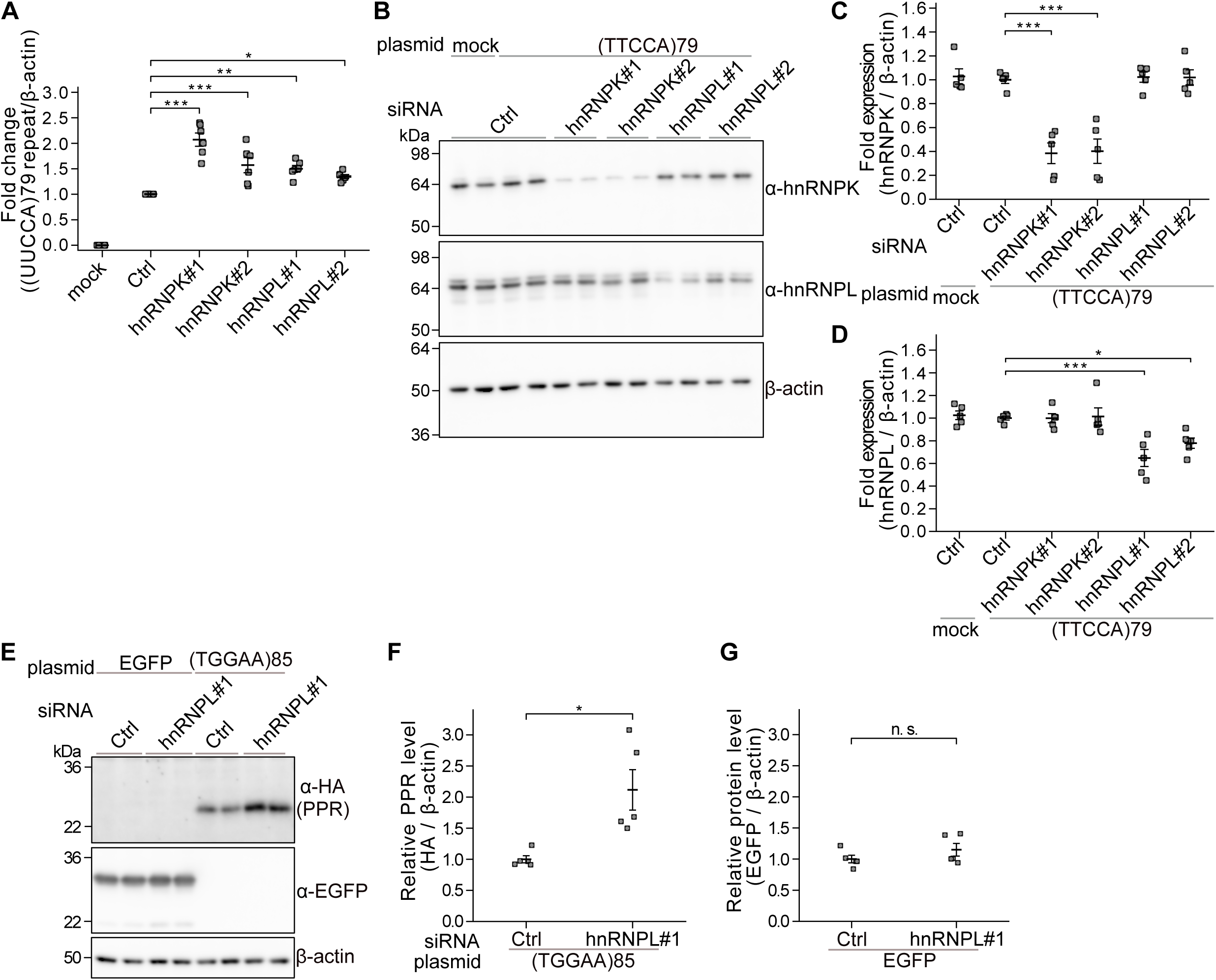
Independent siRNA validation of UUCCA RNA regulation and effects of hnRNPL depletion on PPR and EGFP expression. (A–D) Independent siRNA validation and knockdown efficiency of hnRNPK and hnRNPL in the *TK2*-direction reporter model. (A) RT-qPCR analysis of UUCCA reporter RNA after transfection with two independent siRNAs targeting hnRNPK or hnRNPL in HeLa cells expressing (TTCCA)79. Values were normalized to β-actin and expressed relative to the non-targeting control siRNA condition. Individual values and mean ± SEM (n = 6 independent experiments) are shown. One-way randomized-block ANOVA with Dunnett’s comparisons against control siRNA. Adjusted P values: hnRNPK#1, P = 3.27 × 10^-9^; hnRNPK#2, P = 0.000501; hnRNPL#1, P = 0.00182; hnRNPL#2, P = 0.0302. (B–D) Representative immunoblots of hnRNPK, hnRNPL and β-actin after the indicated siRNA treatments (B), and protein quantification for hnRNPK (C) and hnRNPL (D). Protein levels were normalized to β-actin and expressed relative to the control siRNA condition in (TTCCA)79 cells. Individual values and mean ± SEM (n = 5 independent experiments) are shown for C and D. One-way randomized-block ANOVA with Dunnett’s comparisons against control siRNA. Adjusted P values: hnRNPK#1, P = 0.000112; hnRNPK#2, P = 0.000125; hnRNPL#1, P = 0.000175; hnRNPL#2, P = 0.0135. (E–G) Effects of hnRNPL depletion on PPR and EGFP protein expression: representative immunoblots (E) and quantification of PPR (F) and EGFP (G). Values were normalized to β-actin and expressed relative to the control siRNA condition. Individual values and mean ± SEM (n = 5 independent experiments) are shown for F and G. Two-tailed paired Student’s t-test: P = 0.0353 for F and P = 0.0820 for G. *P < 0.05; **P < 0.01; ***P < 0.001; n.s., not significant.

**Figure EV4.**
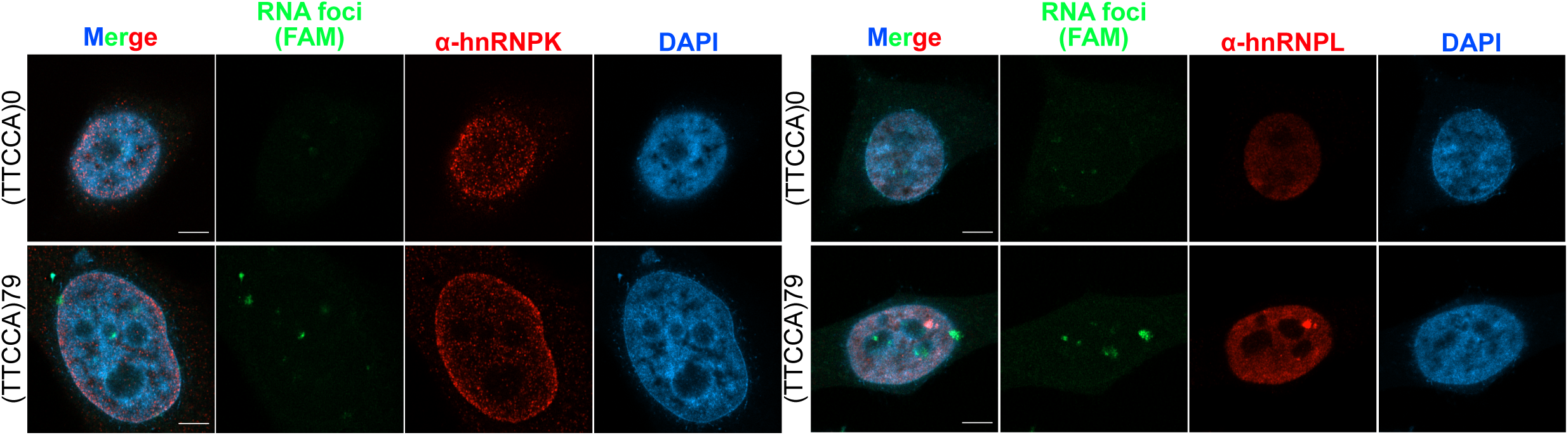
Localization of hnRNPK and hnRNPL relative to *TK2*-direction UUCCA repeat RNA. Combined RNA FISH and immunofluorescence in HeLa cells expressing repeat-minus (TTCCA)0 or expanded (TTCCA)79 constructs. UUCCA repeat-probe signals (FAM, green), hnRNPK or hnRNPL (red) and DAPI-stained nuclei (blue) are shown. No clear focal enrichment of hnRNPK or hnRNPL in FAM-positive RNA foci was detected under the conditions tested. Scale bars, 5 μm.

**Figure EV5.**
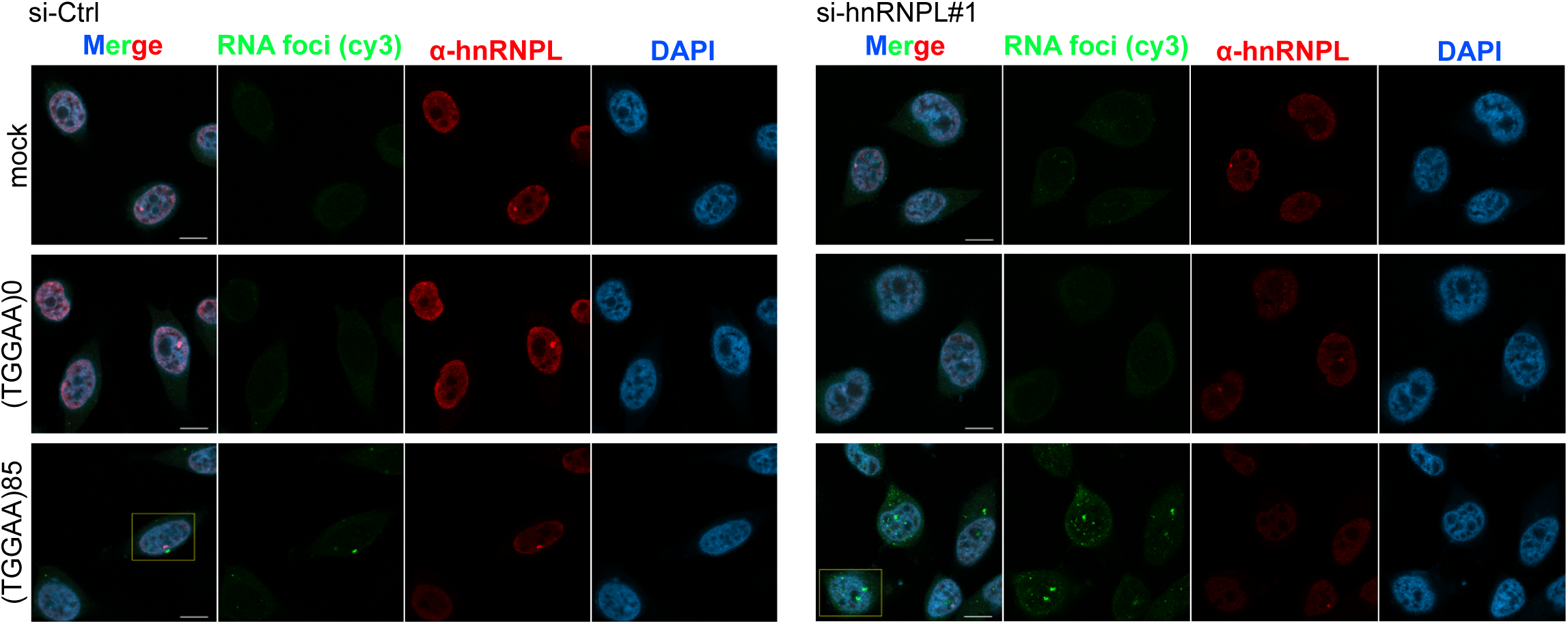
Wider-field RNA FISH and hnRNPL immunofluorescence after hnRNPL knockdown. Combined RNA FISH and immunofluorescence in HeLa cells expressing (TGGAA)0 or (TGGAA)85 and treated with control siRNA or si-hnRNPL#1. UGGAA repeat-probe signals are shown in green (Cy3), hnRNPL in red and DAPI-stained nuclei in blue. Yellow boxes indicate regions enlarged in Fig. 4E. Scale bars, 5 μm; quantification is in Fig. 4F.

